# Polynomial-time enumeration of Louvain clusterings across all resolution values in single-cell RNA sequencing

**DOI:** 10.64898/2026.12.13.773765

**Authors:** Junbo Wang, Guobin Li, Yuepeng Ding, Junrong Chen, Gen Li, Suijun Chen, Junbo Zeng, Jianyou Liao, Yiqing Zheng, Maojin Liang

## Abstract

In single-cell RNA sequencing, researchers typically compare Louvain clusterings at a finite set of resolutions. Resolution selection is largely subjective, and finite sampling can miss better partitions. We present MML, which enumerates all final Louvain partitions across nonnegative resolutions. We prove that on Jaccard shared nearest-neighbor graphs with fixed neighborhood size and deterministic Louvain rules, MML requires polynomially many exact arithmetic operations. MML exactly optimizes any polynomial-time clustering criterion over these partitions without manual resolution tuning. Across 16 datasets, the relative performance of clustering criteria varied markedly with resolution range and sampling interval. MML enables fairer comparisons by enumerating all attainable partitions without a grid or upper limit. In two mouse studies, Louvain directly recovered populations defined by marker-guided merging. Partitions selected using MML and clustering criteria closely matched the manual groupings (adjusted Rand indices, 0.834 and 0.934). MML revealed how neighborhood size can limit Louvain’s recovery of known populations.

## Introduction

Single-cell RNA sequencing (scRNA-seq) allows researchers to distinguish cell subtypes in human tissues and to ask which of them are affected by disease.^1–3^ In human blood, for example, cells previously grouped together as CD1C-positive dendritic cells fell into two transcriptionally distinct populations.^2^ In Alzheimer’s disease, single-nucleus RNA sequencing revealed that particular neuronal subtypes were selectively depleted in specific brain regions.^3^ Detecting such changes requires distinguishing expression differences between subtypes from variation within a subtype. This distinction is particularly difficult when related cells span a continuum of expression states.^4,5^

One of the most widely used approaches is to connect cells with similar expression profiles in a graph and use Louvain to find groups of closely connected cells.^5,6^ The resolution parameter *r* controls how finely Louvain divides the graph. Higher values generally yield more clusters.^7,8^ Seurat uses Louvain by default in FindClusters, and Cell Ranger uses it for graph-based clustering.^8,9^ Early Scanpy workflows also used Louvain. The current Scanpy tutorial recommends Leiden.^5,10^

In an atlas of the adult fly brain, the same cells formed between 87 and 151 clusters depending on the resolution.^11^ The criteria used to choose among partitions vary across studies. In fetal bone marrow, investigators tested resolutions from 0.1 to 0.9 and chose a partition on the basis of cluster stability and prior biological knowledge.^12^ In a human kidney atlas, when two resolutions gave the same number of cell types, the investigators favored the one that left fewer cells unannotated.^13^

Several tools help researchers make this choice. Clustree shows how cells change groups across resolutions. The chooseR workflow measures how often cells stay together after subsampling, and MultiK examines how often particular cluster counts recur across subsamples and 40 resolution settings.^14–16^ In each case, the resolutions tested determine which partitions the researcher can consider. The choice of criterion then determines which partition to report.

At a given resolution *r*, Louvain seeks to maximize modularity (*Q_r_*). Yet maximizing *Q_r_* can itself lead to an incorrect partition.^6,7^ Modularity compares the total weight of connections within groups with the weight expected from each cell’s overall connectivity. The resolution *r* multiplies this expected weight.^7^ Fortunato and Barthélemy showed that in large networks, maximizing classical modularity (*Q*_1_) can merge small, well-defined communities.^17^ Raising the resolution can keep these communities separate.^7^ However, Lancichinetti and Fortunato constructed networks in which the resolution needed to separate two small communities would already split a larger one. In those networks, the planted partition cannot maximize *Q_r_* at any resolution.^18^

Louvain is a greedy algorithm, so even at a fixed resolution it can fall short of the global maximum of *Q_r_*.^6^ Could this apparent limitation allow Louvain to recover a partition that global modularity maximization misses? Previous studies found that intermediate partitions from a single Louvain run can agree more closely with the planted communities despite having lower modularity.^6,19^ We therefore shifted our focus from these intermediate partitions to the full set of final partitions that Louvain can return across all nonnegative resolutions. We sought to determine whether Louvain could recover the planted communities and whether a criterion other than *Q_r_* could identify that partition.

Here we present MML (maximum modularity in Louvain), which enumerates all such final partitions without requiring a resolution grid or an upper limit. We use MML to determine how closely Louvain can recover known cell populations and whether clustering criteria select the best match. We also extend MML to Seurat’s multi-start Louvain algorithm and a specified Leiden model.

### Louvain’s greedy search can overcome the resolution limit of modularity by returning suboptimal partitions at resolutions that finite sampling may miss

Following Lancichinetti and Fortunato,^18^ we constructed a network of 24 vertices with three planted communities. In this network, the planted partition cannot maximize modularity at any resolution. One community contained 16 vertices. The other two each contained four vertices, all connected to one another. A single edge linked each pair of communities (Fig. 1a).

**Figure 1.**
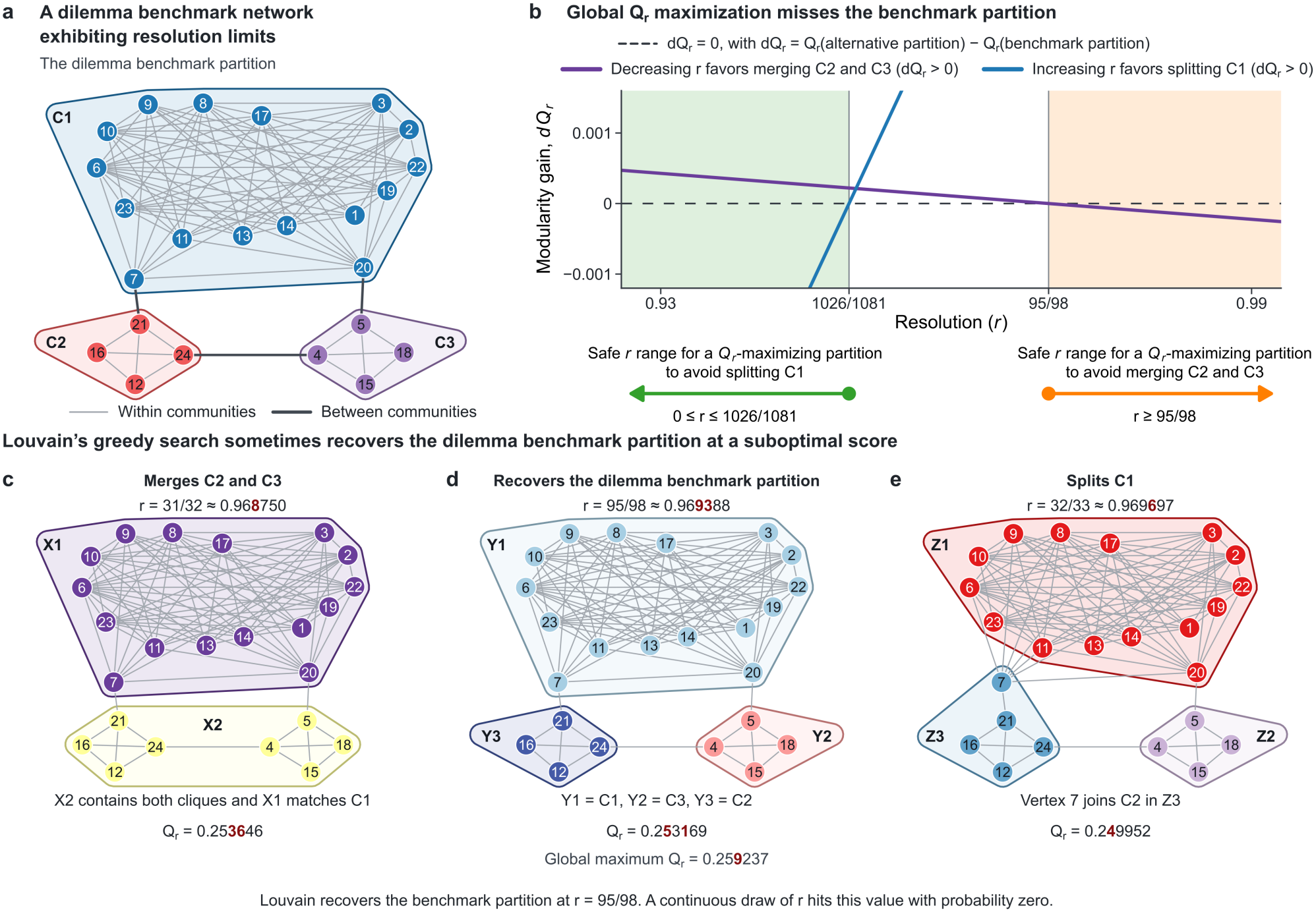
Limits of modularity maximization in community detection. **a,** The 24-vertex network has 95 undirected edges. The outlines mark the three planted communities. C1 contains 16 vertices, and C2 and C3 are four-vertex cliques. One edge connects each pair of communities. **b,** Each line shows the change in *Q_r_* from the planted partition at the indicated resolution. The purple line shows the gain from merging C2 and C3. The blue line shows the gain from separating vertices 7, 9, 11, 20 and 22 from the rest of C1. The shaded ranges where the split (green) or the merger (orange) gives no gain are disjoint. **c–e,** Final Louvain partitions at three resolutions, with vertices in the same positions as in **a**. At 31/32, the two cliques merge (**c**). At 95/98, Louvain recovers the planted partition with a lower *Q_r_* than the global maximum (**d**). At 32/33, vertex 7 joins C2 (**e**). Burgundy digits highlight differences between nearby values. The probability statement in the figure refers to drawing the particular value 95/98 from a continuous distribution. **Louvain rules.** Simple Louvain starts from singleton vertices and visits them in numerical order. A move requires a strictly positive gain. Ties between equally improving destinations go to the community with the smallest ID. After a pass with no moves, communities are contracted and ordered by their smallest original vertex. Iteration ends when no further contraction occurs.

For the two small communities to remain separate at the modularity optimum, *r* must be at least 95/98. Below this value, merging them increases *Q_r_*. Yet to keep the large community intact, *r* must be at most 1026/1081. Above this value, splitting it increases *Q_r_*. The first threshold exceeds the second, so the two conditions can never hold together (Fig. 1b).

We then compared the final partitions returned by Louvain at three nearby resolutions, keeping the vertex order and the rules for moves and ties fixed. At *r* = 31/32 (0.968750), Louvain merged the two cliques (Fig. 1c). At *r* = 95/98 (approximately 0.969388), it recovered all three communities and assigned every vertex correctly. This partition scored 0.253169, below the global maximum of 0.259237 at that same resolution (Fig. 1d). Raising *r* slightly to 32/33 (approximately 0.969697) still yielded three communities, but vertex 7 moved from the large community into one of the cliques (Fig. 1e). A comparison of cluster counts alone would have missed this change in membership.

At 95/98, Louvain recovered the planted communities because its greedy search fell short of the modularity maximum. Testing only the two nearby resolutions would have missed this result. More generally, when none of the sampled resolutions recovers the planted communities, the researcher cannot tell from the sample alone whether a suitable resolution exists or where it lies.

Listing every final Louvain partition together with the resolutions that produce it would resolve this uncertainty. The challenge is the size of the search. The number of ways to partition *n* cells grows faster than any polynomial in *n*. Even deciding whether some partition of a graph reaches a given threshold of classical modularity is NP-complete.^20^ But if we fix the graph and the Louvain rules, we need only the partitions that Louvain can reach by varying one parameter. Can we enumerate all of them in polynomial time?

### MML enumerates all final Louvain partitions across nonnegative resolutions in polynomial time

We proved that complete enumeration is possible in polynomial time on a fixed Jaccard shared nearest-neighbor (SNN) graph with positive total edge weight and a fixed number *k* of neighbors per cell (Supplementary Note 1). With the visit order and the rules for moves and ties fixed, we can enumerate every final Louvain partition over all nonnegative resolutions using a number of exact arithmetic operations bounded by a polynomial in the number of cells, *n*. We illustrate MML with the deterministic multilevel Louvain algorithm (Simple Louvain) used in our main experiments. The same approach applies to the two Louvain variants in Seurat and a specified Leiden model under the conditions in Supplementary Note 1.

Gupta and Roughgarden showed that for certain greedy algorithms, a single run can represent many parameter values as long as the score comparisons lead to the same decisions.^21^ For Louvain, consider the first cell visited. Each possible move has a modularity gain that varies linearly with *r*. Staying put gives a gain of zero. Plotting these gains reveals where each choice wins (Fig. 2a).

**Figure 2.**
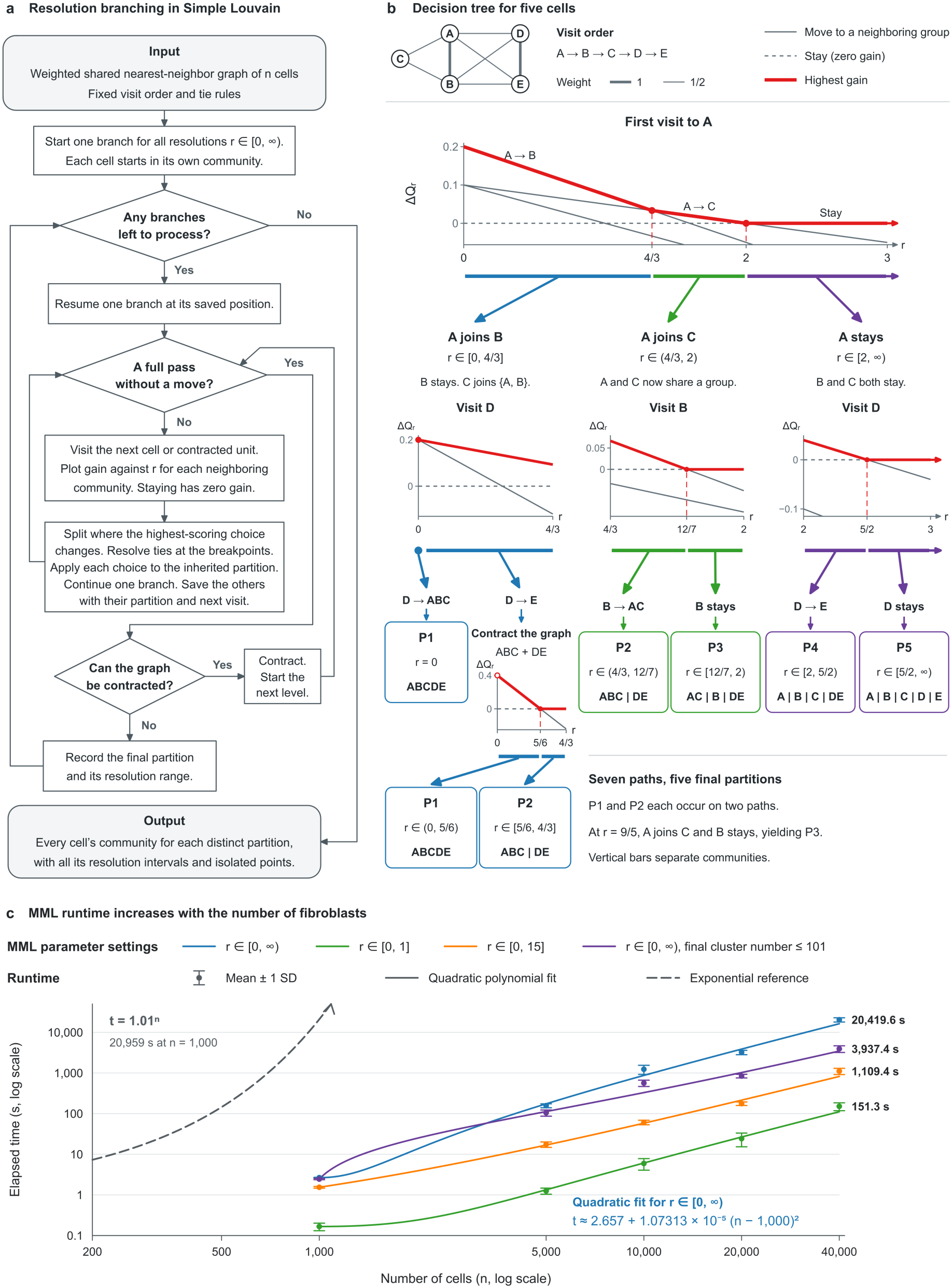
Resolution branching and runtime of MML. **a,** MML starts Simple Louvain from *n* single-cell communities on a fixed, weighted shared nearest-neighbor graph. At each visit, the resolution range splits where the highest-gain choice changes. Each branch updates the inherited partition and resumes at the next visit. The cell stays if the maximum gain is zero. Positive ties favor the community with the smallest identifier at that level. After a pass without moves, communities are contracted if possible. Once all branches finish, the algorithm reports each distinct partition, its cell memberships and all corresponding intervals or isolated resolutions. Rounded boxes mark input and output, rectangles show operations and diamonds mark decisions. **b,** Circles represent the five cells of a constructed example, visited alphabetically. Each cell has three neighbors, including itself. Edges connect pairs with Jaccard similarity above 1/5. Thick and thin edges have weights 1 and 1/2, respectively. Each plot shows modularity gain Δ*Q_r_* (vertical axis) against resolution *r* (horizontal axis). Thin gray lines represent moves, the dashed line marks staying and the thick red line traces the highest gain. Filled red dots mark ties between winning choices. Blue, green and purple arrows follow A joining B, joining C and staying, respectively. Arrows span intervening visits or levels with a common outcome. On the left, B stays and C joins {A, B}. At *r* = 0, the tie rule sends D to {A, B, C}, followed by E. For *r* > 0, D joins E. ABC and DE then merge after contraction for 0 < *r* < 5/6. In the middle, B joins {A, C} below 12/7 and otherwise stays. On the right, B and C stay. D joins E below 5/2 and otherwise stays. Each leaf gives its resolution range or isolated point, partition identifier and members. Vertical bars separate communities. The seven leaves yield five partitions, with P1 and P2 each reached twice. **c,** Runtime on subsamples of the fibroblast atlas.^22^ Each point shows the mean time for five graphs, and error bars show one sample standard deviation. Each graph was tested under all four conditions using Simple Louvain with eight workers. Timing covers the enumeration call after graph loading. Both axes use logarithmic scales. The horizontal axis shows cell count and the vertical axis shows elapsed time in seconds. Labels on the right give observed means at 40,000 cells. Blue, green and orange show all nonnegative resolutions, 0 to 1 and 0 to 15, respectively. Purple shows all nonnegative resolutions restricted to final partitions with at most 101 clusters. Solid curves are quadratic fits anchored at the 1,000-cell means. We fitted nonnegative coefficients for the linear and quadratic terms in (*n* − 1,000) by minimizing squared relative errors. The displayed equation describes the unrestricted search. The dashed line shows the exponential reference 1.01*^n^* seconds. Supplementary Note 1 gives the polynomial bound.

MML follows all resolutions together until the winning choice changes. It then splits the range and continues each branch from the partition reached so far. At a crossing, MML applies the same tie rule as Louvain. When a full pass makes no changes, Louvain contracts each community to a single vertex and continues on the smaller graph. A branch ends when no further contraction is possible.

For example, in a network of five cells (Fig. 2b), the first cell, A, joins B for 0 ≤ *r* ≤ 4/3, joins C for 4/3 < *r* < 2 and stays alone for *r* ≥ 2. These three choices give three branches. On the middle branch, B joins A and C below 12/7. At 12/7 the gain falls to zero, so B stays in place. Two branches can still end with the same groups. Whether A first joins B or C, Louvain can finish with {A, B, C} and {D, E}. In all, seven branches give five distinct final partitions.

We returned to the 24-vertex network in Fig. 1. MML found 24 distinct final partitions. Only *r* = 95/98 recovered the planted communities. No matter how fine a regular grid is, it will miss this partition unless it includes that exact value. When we scored all 24 partitions using the same classical modularity *Q*_1_, the planted partition ranked first.

To measure how enumeration time scales with cell number, we selected 120,583 fibroblasts from healthy tissues in the atlas of Buechler et al.^22^ We drew five random samples at each of five sizes ranging from 1,000 to 40,000 cells and built a Jaccard SNN graph with 20 neighbors for each sample. With eight worker threads, mean runtime for exhaustive enumeration rose from 2.7 s for 1,000 cells to 2.6 min for 5,000, 20.6 min for 10,000, 53.6 min for 20,000 and 5.67 h for 40,000 (Fig. 2c). A quadratic fit to the mean runtimes suggested that MML’s runtime grows polynomially with the number of cells *n*. The measured times were far below the exponential reference curve in Fig. 2c.

In practice, researchers can substantially reduce MML’s runtime by restricting the search to partitions relevant to their study. We used a simple model of transitions between cell subtypes to set an illustrative limit of 101 clusters (Methods). On the same five graphs of 40,000 cells each, enumerating all partitions with at most 101 clusters across all nonnegative resolutions took 65.6 min on average, an 81% reduction. Researchers who can estimate an upper limit on resolution can restrict the range instead. With no limit on cluster count, setting the upper limit to 15 reduced mean runtime to 18.5 min and setting it to 1 reduced it to 2.5 min (Fig. 2c). To demonstrate MML’s ability to enumerate all partitions as *r* varies from zero to infinity, we left both resolution and cluster count unrestricted in the main analyses unless otherwise specified.

### MML removes the need to choose a resolution step or upper limit when comparing clustering criteria

By enumerating all final Louvain partitions as *r* varies from zero to infinity, MML removes the need to choose a sampling interval or a resolution range. We examined how these choices affect the ranking of clustering criteria in 16 datasets from 12 studies, including five overlapping subsets from a single study of immune cells (Fig. 3a and Supplementary Fig. 1).^23^ Some reference labels came from cell identities recorded before sequencing and others from published cluster assignments. In the adult fly ventral nerve cord dataset, for example, we used the 120 clusters reported by Allen et al. at *r* = 12.^24^

**Figure 3.**
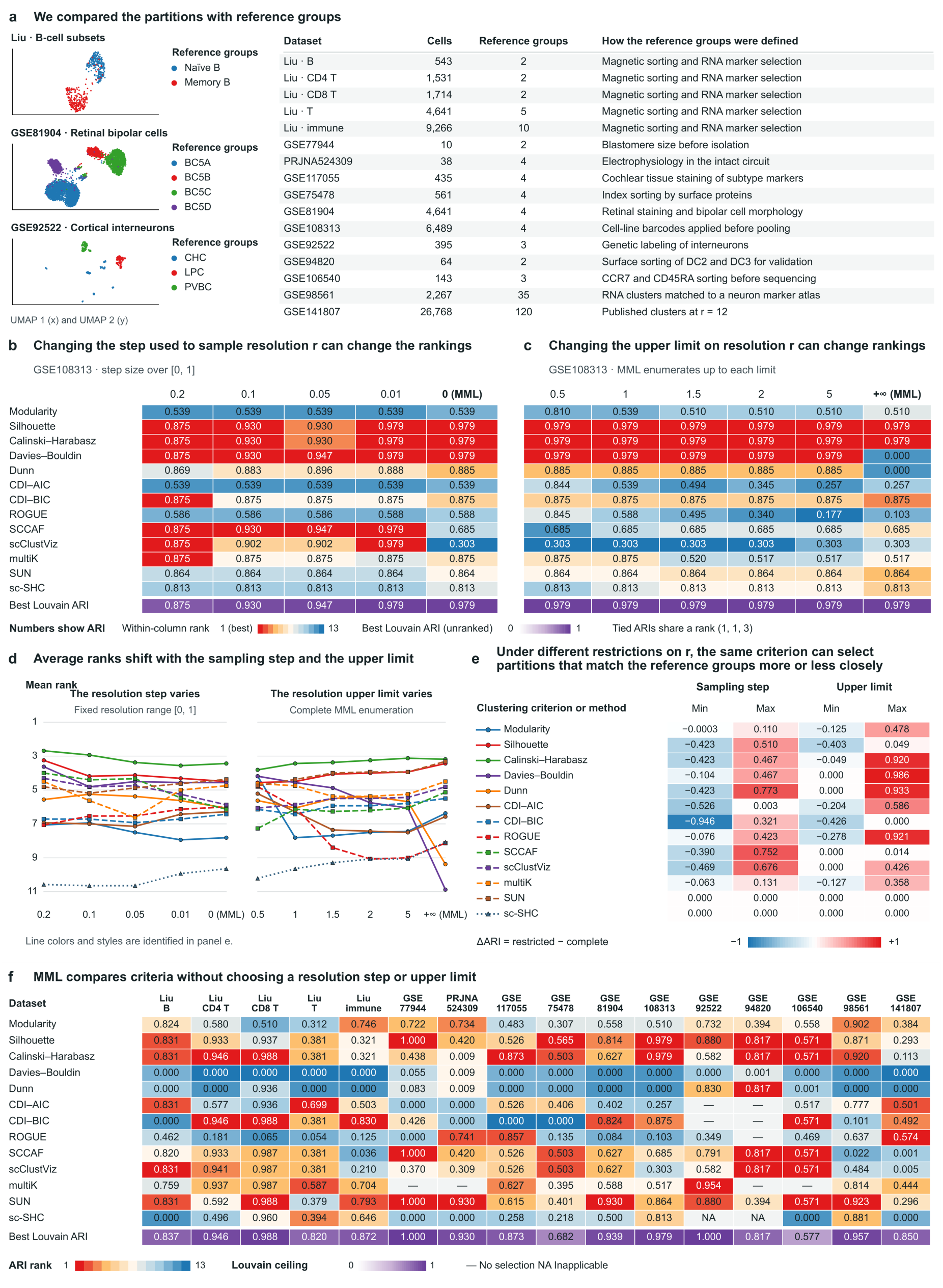
The resolution step and upper limit can change which clustering criteria best recover the reference groups. **a,** Each point in the UMAP plots is a cell, colored by its reference identity. The three examples show naïve and memory B cells, four subtypes of retinal bipolar cells and three genetically labeled cortical interneuron types. The table gives the number of labeled cells, the number of reference groups and the evidence for the labels in all 16 datasets. The five overlapping datasets labeled Liu are subsets of the immune cells profiled by Fu et al.^23^ **b,c,** Each number is the ARI of the partition selected for the four-cell-line mixture (GSE108313). In **b**, the range stays at 0 to 1 while the sampling step decreases. The last column includes every partition in this interval. In **c**, each column includes every partition from zero through the indicated upper limit. The final column covers all nonnegative resolutions. The key shared by **b** and **c** shows how to read the ranks and the highest attainable ARI. SUN and sc-SHC each provide one fixed partition wherever applicable. **d,** Lines track the mean rank of each criterion or method as the step decreases (left) or the upper limit increases (right). Rank 1 is at the top. For each line, the same cohorts contribute at every setting. Within each cohort, the same methods are compared throughout. Line colors and symbols are identified in **e**. **e,** Each row shows the smallest and largest observed differences in ARI (restricted minus exhaustive search). The comparison is with exhaustive search over 0 to 1 for the step and over all nonnegative resolutions for the upper limit. Blue indicates lower ARI under restriction and red indicates higher ARI. **f,** Each column shows one cohort after the upper limit and the sampling grid have both been removed. In **b**, **c** and **f**, numbers are ARIs and warmer colors indicate higher rank within the column. Ranks use unrounded values, and equal values share a rank. When several distinct partitions tie for a criterion’s best score, we report their mean ARI. The purple row gives the highest ARI among the available Louvain partitions and is excluded from the ranking. A dash indicates that a criterion selected no partition. NA indicates that a comparison method was inapplicable. Supplementary Fig. 1 shows the reference groups for all 16 datasets. Supplementary Fig. 2 shows how the sampling step and the upper resolution limit affect the rankings in each cohort. Supplementary Fig. 3 compares those rankings with the corresponding exhaustive searches.

For each dataset, we fixed the SNN graph and the Louvain rules. For each of 11 criteria, we identified the best-scoring partitions without using the reference labels. We measured agreement between each selected partition and the reference partition using the adjusted Rand index (ARI) and ranked the criteria by ARI. An ARI of 1 indicates identical partitions. Where applicable, we also included the fixed partitions returned by SUN and sc-SHC for comparison.^25,26^

Which criteria ranked first depended on the sampling interval. In a mixture of four cell lines (GSE108313), antibody barcodes identified the origin of each of 6,489 cells.^27^ Over [0, 1], step sizes of 0.2 and 0.01 yielded 6 and 56 of the 82 partitions that MML identified (Supplementary Fig. 2). At a step size of 0.05, scClustViz ranked fifth (mean ARI of 0.902 for two tied partitions), behind mean silhouette width (ARI 0.930). At 0.01, both tied for first (ARI 0.979). Yet when MML enumerated the same range exhaustively, scClustViz selected a partition with an ARI of only 0.303 (Fig. 3b). In CD4 T cells, halving the step from 0.2 to 0.1 moved CDI–BIC from last (ARI 0) to joint first (ARI 0.941). Even at 0.01, grid sampling and exhaustive enumeration over [0, 1] yielded different rankings in 5 of 16 datasets (Supplementary Figs. 2 and 3).

The upper resolution limit also affected the rankings. We enumerated all partitions from zero to each of five limits (0.5, 1, 1.5, 2 and 5) and repeated the comparison without a limit. In the cell-line mixture, raising the limit from 0.5 to 5 lowered the ARI of the partition selected by ROGUE from 0.845 to 0.177. ROGUE fell from eighth to last among 13 methods (Fig. 3c). We separately sampled [0, 0.5] and [0, 5] at intervals of 0.01. In both cases, ROGUE selected the same partition as it did under exhaustive enumeration of the corresponding range. Across 15 comparable datasets, ROGUE’s mean rank under exhaustive enumeration fell from 4.8 at a limit of 0.5 to 9.0 at a limit of 5 (Fig. 3d and Supplementary Table 1A). The direction of change depended on the dataset and criterion (Fig. 3e). In the adult fly ventral nerve cord (GSE141807), raising the limit from 2 to 5 reversed the top two ranks. The ARI rose from 0.499 to 0.682 for ROGUE and from 0.515 to 0.681 for CDI–AIC (Supplementary Fig. 2). Even with an upper limit of 5, rankings differed from those across all nonnegative resolutions in 14 of 16 datasets (Supplementary Fig. 3). In the cell-line mixture, removing this limit reduced the ARI of the partition selected by the Davies–Bouldin index from 0.979 to below 0.001 (Fig. 3c).

When MML enumerates all attainable partitions (step 0, upper limit +∞ in Fig. 3), the choice of sampling interval or upper limit no longer affects the rankings. This allows a fairer comparison of criteria within each dataset. In 6 of 16 datasets, at least one criterion uniquely selected a partition with the highest attainable ARI. In three more datasets, partitions with the highest attainable ARI appeared only among tied best-scoring partitions (Fig. 3f and Supplementary Table 2). Applying MML to Leiden, we found that the relative performance of clustering criteria also varied with the resolution range and sampling interval (Supplementary Fig. 4).

### MML turns any polynomial-time scoring criterion or method into a Louvain clustering algorithm that optimizes its score

As shown above, combining MML with a scoring rule yields a Louvain clustering algorithm that finds the partitions with the best score (Fig. 4a). Under the conditions of our proof, both the number of partitions and the number of resolution intervals are bounded by polynomials in the number of cells. If we can check eligibility, compute scores and compare them in polynomial time, we can also find all optimal partitions in polynomial time. For criteria that use gene expression measurements, the input size includes the bits needed to represent those measurements. We can reuse the same enumeration for any rule meeting these conditions.

**Figure 4.**
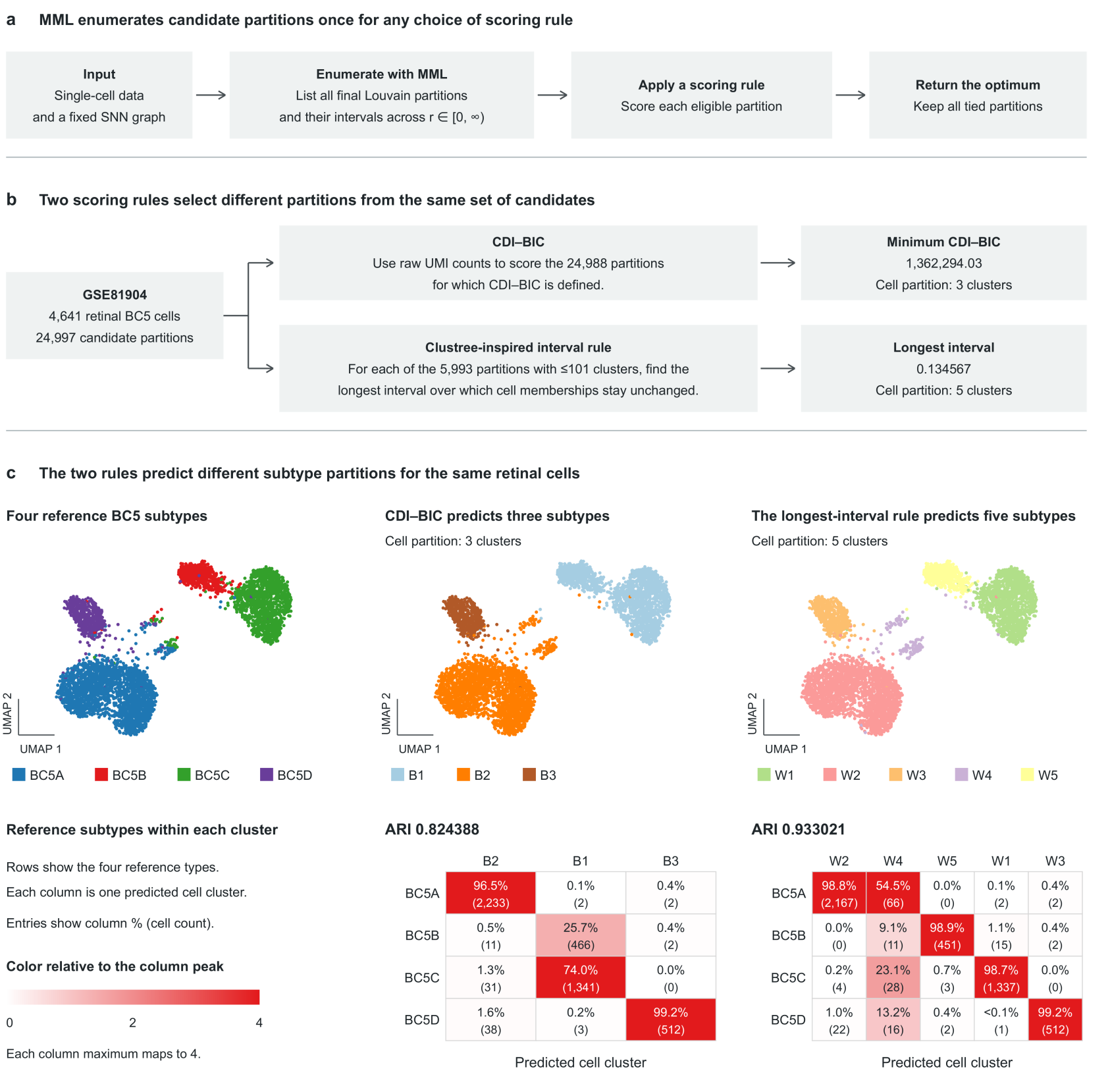
One Louvain enumeration supports different rules for choosing a partition. **a,** MML lists every distinct final partition on the fixed graph and its resolution intervals. Any scoring rule can then select its best partition, retaining all ties. **b,** Both rules start from the same 24,997 partitions of 4,641 retinal BC5 cells. The cell partition that minimizes CDI–BIC, calculated from raw UMI counts, has three clusters. The rule inspired by *clustree* considers partitions with at most 101 clusters. It selects the five-cluster cell partition that remains unchanged over the widest continuous resolution interval, approximately (0.089021, 0.223588]. **c,** The same cells are colored by reference subtype (left) or by the subtypes predicted by CDI–BIC (middle) and the longest-interval rule (right). UMAP coordinates are from Fig. 3 and were computed without reference labels. Each matrix column gives the percentage of cells in one predicted cluster that belong to each reference subtype, with cell counts in parentheses. Columns are ordered by their most abundant subtype, then by decreasing count for that subtype. The white-to-red scale is normalized within each column, with 4 marking its highest percentage. The adjusted Rand index (ARI) measures agreement with the reference.

We illustrate this approach by applying two scoring rules to the same 4,641 retinal bipolar cells from GSE81904. Shekhar et al. identified four subtypes among these cells, BC5A through BC5D.^28^ We used these subtype labels to evaluate the partition selected by each rule.

We first combined MML with the Clustering Deviation Index (CDI). CDI balances a model’s fit to gene expression counts against its complexity.^29^ With the Bayesian information criterion penalty (CDI–BIC), lower scores indicate better partitions. Of the 24,997 Louvain partitions we submitted to CDI for scoring (Fig. 4b), 24,988 received a score. In the remaining nine, no cluster contained the minimum of three cells required by the implementation. The partition with the lowest CDI–BIC had three clusters (ARI 0.824, Fig. 4c, middle).

The second scoring rule was inspired by clustering trees, which show how cell membership changes with resolution.^14^ To favor partitions that persist as resolution changes, we scored each partition by the width of the resolution interval over which all cell assignments remained unchanged. If a partition recurred, we used its longest continuous interval. At sufficiently high resolutions, every cell forms its own cluster, and this partition persists over an unbounded interval. We limited the search to partitions with at most 101 clusters to exclude this case.

Of the 5,993 eligible partitions, the one that persisted from a resolution of approximately 0.0890 to 0.2236 spanned the widest interval (0.1346). It divided the cells into five clusters and had an ARI of 0.933 against the reference labels (Fig. 4c, right).

### MML reveals that Louvain can directly recover cell populations previously identified by marker-guided cluster merging

To reconcile Louvain clusters with prior biological knowledge, researchers sometimes merge clusters manually based on the expression of established marker genes. Deciding which clusters to merge can be subjective.^30^ Researchers often cannot tell whether sparse sampling simply missed a resolution at which Louvain would recover the expected populations directly. MML can reveal whether Louvain can recover the expected populations without manual merging and whether a clustering criterion selects a partition that does so.

We revisited two mouse studies in which investigators used marker expression to guide the merging of Louvain clusters. Vink et al. combined 11 Louvain clusters of 968 embryonic cells into five populations using lineage markers and hierarchical clustering.^31^ Gerber et al. combined the four clusters of Schwann cells (673 cells, postnatal day 60) into two types (Fig. 5a,b).^32^

**Figure 5.**
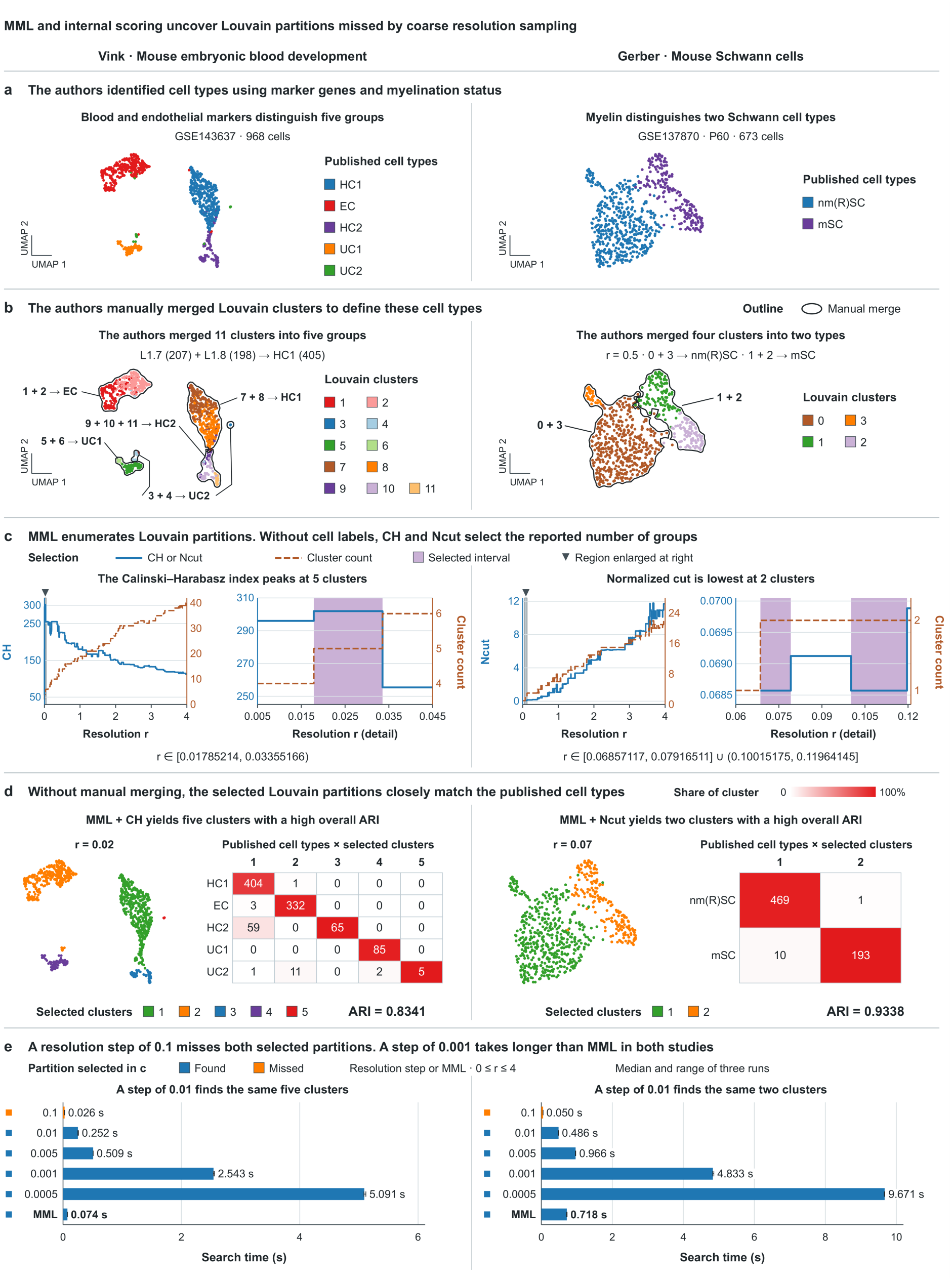
MML and internal scoring uncover Louvain partitions missed by coarse resolution sampling. **a,** Published cell groups in mouse embryonic blood development (Vink et al., 968 cells, GSE143637, left) and mouse sciatic nerve at postnatal day 60 (Gerber et al., 673 Schwann cells, GSE137870, right).^31,32^ Each point represents one cell. We used the same UMAP coordinates for each study in **a**, **b** and **d**. **b,** Colors identify the original Louvain clusters. Black outlines and labels show how the authors merged them. Vink et al. combined clusters 1 and 2 into endothelial-like cells (EC), 7 and 8 into HC1, 9–11 into HC2, 5 and 6 into UC1 and 3 and 4 into UC2. Expression of *Cdh5* and *Ly6a* helped distinguish the two hematopoietic populations (HC1 and HC2). UC1 and UC2 were of uncertain identity. Two lines link the spatially separated clusters 3 and 4 to UC2. Gerber et al. combined clusters 1 and 2, enriched in *Mpz* and *Mbp* transcripts, into myelinating Schwann cells (mSC) and clusters 0 and 3, expressing *Ngfr* and *Ncam1*, into nonmyelinating Remak Schwann cells (nm(R)SC). **c,** In each pair, the left plot shows the full search from 0 to 4. The right plot enlarges the region marked by the triangle. Solid blue lines give scores (left axes) and dashed brown lines give cluster counts (right axes). We maximized the Calinski–Harabasz index (CH) for Vink and minimized weighted normalized cut (Ncut) for Gerber. Purple bands show every interval yielding the selected partition, with endpoints rounded to eight decimal places. We built the Vink graph using 20 principal components and five neighbors, and the Gerber graph using 12 batch-corrected canonical correlation dimensions and 20 neighbors. We explored 81 scoring settings for Vink and 40 for Gerber. Among settings with finite scores for every eligible partition, 8 of 78 for Vink and 4 of 40 for Gerber selected the same unique optimum as the criterion shown. **d,** Each UMAP shows the selected partition at one representative resolution. Matrix rows give the published cell groups and columns the selected clusters. Numbers are cell counts. Red intensity indicates each group’s percentage within a column. The adjusted Rand index (ARI) measures agreement across all cells. In Vink, cluster 1 contained 404 HC1 cells and 63 cells from other groups, including 59 HC2 cells. **e,** Each grid started at zero and included both endpoints of [0, 4]. Blue bars indicate that the search found the exact partition selected in **c**. Orange bars indicate that it missed that partition. Bars and numbers give the median time in seconds across three single-threaded runs of Simple Louvain. Whiskers span the minimum and maximum. Timing covers the search and removal of duplicate partitions and excludes graph construction, scoring and file output.

To reconstruct the SNN graphs as closely as possible, we followed the published methods and, for Gerber et al., the available analysis code. We selected the graph settings and scoring rules after examining the published annotations (Methods). MML enumerated all Simple Louvain partitions over 0 ≤ *r* ≤ 4 (Fig. 5c, full range on the left and detail on the right). In both studies, Louvain produced partitions that closely matched the published groups without manual merging. In embryonic cells, the five-cluster partition at *r* ≈ 0.018–0.034 had the highest Calinski–Harabasz index (CH)^33^ among 122 partitions (ARI 0.8341). In Schwann cells, two intervals (*r* ≈ 0.069–0.079 and 0.1002–0.120) yielded the same two-cluster partition. It minimized the weighted normalized cut (Ncut)^34^ among the 229 of 230 partitions with at least two clusters and agreed with the published labels for 662 of 673 cells (ARI 0.9338, Fig. 5c,d).

Could a finer grid recover the same optimal partition faster than MML? The necessary step size is difficult to predict, and finer grids require more runs. Over [0, 4], a step size of 0.1 (0, 0.1, 0.2, …, 4) requires 41 Louvain runs, compared with 8,001 at 0.0005. We compared five grids with MML over this range, recording runtime and whether the same criterion selected the same partition, cell for cell (Fig. 5e).

In the embryonic cells, only the 0.1 grid was faster than MML (0.026 versus 0.074 s). This grid missed the five-cluster optimum, so CH selected a ten-cluster partition with an ARI of 0.5734, down from 0.8341. All four finer grids found the optimum. The fastest of these, with a step of 0.01, took 0.252 s, 3.4 times as long as MML. In Schwann cells, the 0.1 grid also missed the Ncut optimum, although only two cells differed in their assignments. The 0.01 grid recovered the optimum faster than MML (0.486 versus 0.718 s). All three finer grids recovered the same partition but took longer than MML.

Before merging clusters manually, researchers can therefore use MML to determine whether Louvain can recover the populations they expect on biological grounds and whether a criterion selects the corresponding partition. Extending the search to all nonnegative resolutions left both selections unchanged. The highest attainable ARI with Simple Louvain remained at 0.8535 with six clusters in embryonic cells and 0.9338 with two clusters in Schwann cells (Supplementary Fig. 5).

On the same graphs, Seurat’s multi-start Louvain raised the highest attainable ARI within [0, 4] to 0.9434 in embryonic cells and 0.9697 in Schwann cells. CH still selected the same five-cluster partition in embryonic cells, whereas Ncut selected the best-matching partition in Schwann cells (Supplementary Fig. 6).

### Once the evaluation criterion is chosen, manual tuning of the Louvain resolution is unnecessary, and upstream SNN graph construction can matter more

The two mouse studies showed that the highest attainable agreement with the reference labels can depend on the Louvain rules even when the graph is fixed. How much does the graph itself constrain this agreement? We varied the number of neighbors *k* used to construct the SNN graph, a choice made before Louvain runs.^35^

We selected four datasets with cell identities recorded before sequencing and enough cells to test up to 30 neighbors. We excluded the embryo dataset because it contained only 10 cells.^36^ Northcutt et al. identified four types of crab neurons by electrophysiology (GM, PD, LP and VD, 38 cells).^37^ Paul et al. genetically labeled chandelier cells, parvalbumin basket cells and long-projecting interneurons in mouse cortex (395 cells).^38^ We analyzed 64 dendritic cells from the DC2 and DC3 populations sorted by Villani et al. using surface markers.^2^ In 143 CD4 T cells from Patil et al., the reference populations were central memory, effector memory and CD45RA-expressing effector memory cells, distinguished by CCR7 and CD45RA.^39^

Changing only *k* changed the highest ARI that Louvain could attain across all nonnegative resolutions (Fig. 6). We varied *k* from 1 to 30. Each cell’s list included the cell itself and the *k* − 1 other cells closest to it. At *k* = 1, no edges connected distinct cells, so modularity was undefined. For each of the remaining 116 graphs, MML enumerated all final partitions, and we recorded the highest ARI against the reference labels.

**Figure 6.**
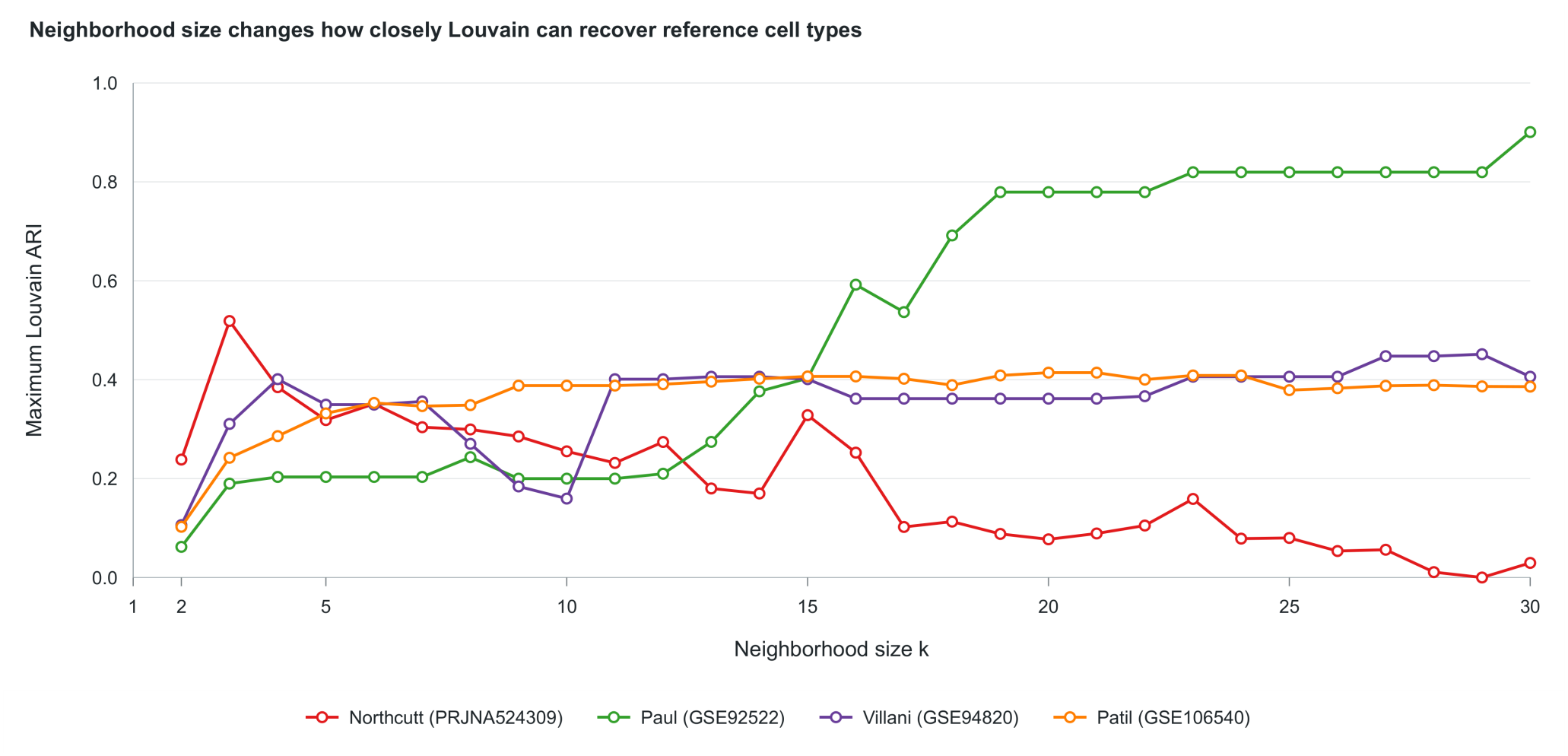
Neighborhood size changes how closely Louvain can recover reference cell types. Each colored line follows one cohort across the same neighborhood sizes, from 1 to 30 in steps of one. Each point is the highest ARI against the reference types among all final partitions that Louvain can return on that graph at any nonnegative resolution. At *k* = 1 there are no edges between cells, so the maximum is undefined and no point is plotted. The point at zero for Northcutt at *k* = 29 is an observed maximum. All cells were retained. Graphs used exact Euclidean neighbors, including the cell itself, and retained Jaccard edge weights of at least 1/15.

In the crab neurons, the maximum ARI fell from 0.519 at *k* = 3 to zero at *k* = 29. In the cortical interneurons, it rose from 0.200 with 10 neighbors to 0.779 with 20 and 0.901 with 30. No resolution on the graph built with 10 neighbors could match the agreement achieved with 30. In the dendritic cells, adding just one neighbor raised the maximum ARI from 0.160 at *k* = 10 to 0.401 at *k* = 11. In the memory CD4 T cells, the maximum rose from 0.103 at *k* = 2 to 0.388 at *k* = 9 and stayed between 0.379 and 0.414 through *k* = 30.

On a fixed Jaccard SNN graph with positive total edge weight, a fixed neighborhood size and deterministic Louvain rules, MML can enumerate all final partitions in polynomial time. Once a criterion is chosen, manual resolution tuning is unnecessary. The construction of the SNN graph can then matter more than resolution tuning because it determines how closely the best attainable Louvain partition matches the reference populations.

## Discussion

For a fixed graph and fixed Louvain rules, MML identifies every final partition attainable over all nonnegative resolutions. Researchers can therefore compare clustering criteria on the same complete set of partitions. Under the conditions of our theorem, if evaluating a criterion takes polynomial time, so does optimizing it exactly over this set.

Louvain’s greedy search can recover communities that global modularity maximization misses. In the ring of 30 cliques studied by Blondel et al., merging pairs of cliques increased modularity.^6,17^ In Fig. 1, the planted communities never maximize *Q_r_*, yet Louvain returns them at exactly 95/98. Any grid that omits this value misses the partition, however fine its spacing.

Gupta and Roughgarden studied continuous parameter searches for greedy algorithms.^21^ In Louvain, each move can alter subsequent comparisons, and contraction changes the graph itself. With a fixed neighborhood size, Jaccard weights share a common denominator independent of the number of cells. This lets us bound both the number of distinct crossings between gain functions and the work along the resulting branches (Supplementary Note 1). The bound counts exact arithmetic operations. Runtime also depends on the number of bits per operation and how often the search branches.

MML shares calculations across resolutions until the moves diverge. The 0.01 grid was faster for Schwann cells but could not rule out a better score elsewhere. At a step of 0.001, grid search and deduplication took 6.7 times as long as MML for Schwann cells and 34 times as long for embryonic cells (Fig. 5e).

A better score can mean poorer agreement with known cell types. In the four-cell-line mixture, removing the resolution limit led the Davies–Bouldin index to select a partition with an ARI below 0.001 even though one with an ARI of 0.979 remained available (Fig. 3c). In retinal cells, the partition that persisted over the widest resolution interval separated two subtypes largely grouped together by CDI–BIC (Fig. 4c).14,28,29

MML also accommodates multiple random starts in Seurat’s Louvain algorithm and community refinement in the Leiden model we tested^40^ (Supplementary Figs. 4 and 6). In embryonic cells, Seurat’s rules made a closer match to the published populations attainable, yet CH still selected the original five-cluster partition. Of 124 cells labeled HC2, 65 matched HC2 in that partition and 115 in the best-matching five-cluster partition. Reference labels informed some graph choices in Fig. 3 and our choice of graphs and criteria in both mouse studies. These choices warrant independent validation.

Graph construction also limits which populations Louvain can recover.^41^ In a subsample of PBMC3k, Li et al. recovered a group of five natural killer cells by varying neighborhood size across cells.^42^ In cortical interneurons, the agreement achieved with 30 neighbors was unattainable at any resolution with 10. In crab neurons, larger neighborhoods reduced the highest attainable agreement (Fig. 6).^37,38^

We also applied MML beyond single-cell transcriptomics (Supplementary Fig. 7). Maximizing classical modularity yielded ARIs close to the attainable maxima for handwritten digits (0.868 versus 0.875) and human activities (0.568 versus 0.585). In the activity data, adaptive sampling at 601 resolutions missed 93 of 394 partitions in [0, 6] yet found the optima for all three criteria tested on sampled partitions.

When clustering disagrees with a biological reference, MML can reveal whether sampling missed a closer match or the criterion failed to select it. If no resolution suffices, researchers can test whether changing the graph or clustering rules improves the best attainable match. Even without reference labels, researchers can use the partitions and their resolution intervals to develop and compare new clustering criteria.

## Methods

### What MML enumerates

We held cell order, graph weights, clustering rules and all settings except resolution fixed. For a resolution *r*, write *P* (*r*) for the partition returned after the last level of Louvain. Two outputs represent the same partition if they put exactly the same pairs of cells together. MML returns each distinct partition and every resolution interval or isolated point that produces it. A partition may recur after an intervening change. The search domain was *r* ≥ 0 unless a finite range was specified.

### Graph and objective

For two cells with *k* neighbors each and *s* neighbors in common, we assigned the Jaccard weight *s*/(2*k*−*s*) to a retained edge. We used symmetric pruning and omitted diagonal entries in Louvain. Let *w_ij_* be the resulting weight, *d_i_* the sum of weights incident to cell *i*, and *T* = *d*_1_ +⋯+*d_n_* > 0. For partition *P* , let *X*(*P*) count internal edge weight in both directions and *Y* (*P*) sum the squared volumes of its communities. A community’s volume is the sum of its cells’ degrees. We used resolution-dependent modularity^6,7^

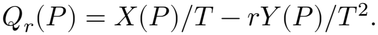

### Simple Louvain

Each cell starts alone. At later levels a unit comprises all cells contracted into a single vertex. We visited units in order of their smallest original cell index. After temporarily removing unit *U*, we considered its former community and neighboring communities. Joining community *C* adds twice the weight *w*(*U*, *C*) linking it to *U* to the internal weight. The squared-volume term increases by 2*d_U_ d_C_* plus a term common to all choices. Thus we compared

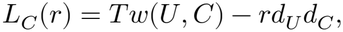

where *d_U_* and *d_C_* denote volumes after removal. A tie with returning to the original community favored staying. Among equally good improvements we chose the smallest current community identifier. We updated memberships immediately. After a full pass without moves, we contracted each community, summing the weights between communities and retaining the original volumes. We stopped when contraction could no longer reduce the number of units.

### Resolution intervals

We split a branch only where the winning choice changed. At a crossing we applied the pointwise tie rule and considered the open intervals on either side separately. Each child inherited all decisions before the split. We merged consecutive pieces only when their union was an interval and the final memberships agreed throughout. Supplementary Note 1 proves coverage and gives the operation bounds for Simple Louvain. It also describes the extensions to Seurat Louvain and Leiden.

### Verification of the search and runtime measurements

#### Constructed networks

To study the resolution limit, we adapted the construction of Lancichinetti and Fortunato.^18^ We sampled 80 of the 120 possible edges within a 16-vertex community without replacement, added two disjoint four-vertex cliques and placed one edge between each pair of communities. We selected a graph and vertex ordering that illustrated recovery at a single resolution (Fig. 1). All 95 edges had unit weight. For the merge and split comparisons, we changed only the indicated communities. The two cliques each had volume 14. Within the larger community, the set of vertices 7, 9, 11, 20 and 22 and its complement had volumes 47 and 115, with 27 edges between them.

We also maximized modularity over all partitions at *r* = 95/98. A binary variable for each unordered vertex pair indicated common membership. For every triple we imposed the three triangle inequalities, including *x_ij_* + *x_jk_* − *x_ik_* ≤ 1. These enforce transitivity. Both terms of the objective are linear in the pair indicators once the diagonal is fixed. We solved the resulting problem by branch and bound and checked the dual bounds with rational arithmetic. Separately, we enumerated the Louvain outputs and scored them at *r* = 1.

For Fig. 2b we placed cells A to E at (6, 4), (5, 6), (9, 1), (3, 5) and (2, 7). Each list contained the cell and its two nearest Euclidean neighbors, with ties resolved by cell index. We retained weights strictly above 1/5.

### Timing experiment

We sampled 1,000, 5,000, 10,000, 20,000 and 40,000 cells from 120,583 healthy-tissue fibroblasts.^22^ We drew five samples per size without replacement within each sample (seeds 20261130–20261154), restored the original cell order and used the first 40 Harmony dimensions. We constructed SNN graphs with Seurat 5.5.0 using 20 Euclidean neighbors, Annoy with 50 trees, no additional normalization of vector lengths and a pruning threshold of 1/15.

We timed one call per graph and condition after loading the graph (R 4.4.2, Linux, eight worker threads). Each graph underwent unrestricted enumeration, enumeration up to 1 or 15, and unrestricted resolution search retaining partitions with at most 101 clusters. To set an illustrative cluster limit for this benchmark, we considered a hypothetical Markov chain with *K* cell subtypes. For each starting subtype, we assumed a one-step transition probability of at least 1% to each of the other *K* − 1 subtypes. Because the probabilities in each row sum to one, 0.01(*K* − 1) ≤ 1, giving *K* ≤ 101. Treating each cluster as a candidate subtype, we used this bound to restrict the search. Researchers can adjust the limit to suit their study or omit it altogether. We report the mean and sample standard deviation across five graphs. We fitted a quadratic in cell count minus 1,000, fixing the intercept at the observed mean for 1,000 cells and minimizing squared relative errors with nonnegative coefficients. The exponential curve was a specified reference, not a fit to the measurements.

### Resolution searches and agreement with reference labels

#### Datasets and graphs

The analysis in Fig. 3 comprised 16 datasets from 12 studies, with 59,506 cell records counting overlapping subsets. The five immune datasets labeled Liu share cells.^23^ We matched expression measurements, graph vertices and reference labels by cell identifier. The references include experimental identities, published annotations and, for the fly ventral nerve cord, published cluster assignments.^24^ Supplementary Note 2 describes the source and graph for each dataset.

We selected some graphs after comparing the highest attainable adjusted Rand index (ARI) with the reference labels. The aim was to include graphs on which Louvain could recover the reference groups closely enough to study how criteria select among partitions. An ARI of 0.8 guided exploration of seven datasets over [0, 1]. We retained Patil and Velten below that target. The fly ventral nerve cord dataset was added later. For the comparison of resolution searches, each dataset contributed one fixed graph. This design tests selection conditional on those graphs.

### Two comparisons

We enumerated the full Simple Louvain path on each graph. To vary sampling density, we extracted partitions at integer multiples of 0.2, 0.1, 0.05 or 0.01 from 0 through 1, including both endpoints. We compared each grid with all partitions reachable on [0, 1]. To vary the search limit alone, we retained every partition whose resolution set intersected the closed interval from zero to 0.5, 1, 1.5, 2 or 5. We compared these sets with unrestricted enumeration. The two comparisons shared the exhaustive search on [0, 1], giving ten distinct settings. We checked inclusion using exact endpoints and counted each distinct partition once per setting. Separately, for the four-cell-line mixture, we extracted partitions at multiples of 0.01 over [0, 0.5] and [0, 5], including both endpoints, and checked whether ROGUE selected the same partition as in each exhaustive search.

### Agreement

We used the ARI to compare cell memberships independently of cluster names.^43^ Given a contingency table of reference and predicted labels, let *a* count cell pairs together in both partitions, *b* and *c* the pairs together in each partition separately, and *N* = *n*(*n* − 1)/2. The expected overlap under random assignment with fixed margins is *bc*/*N*. We computed

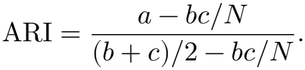

For each setting we calculated both the ARI of the partitions selected without the reference labels and the highest ARI among all available partitions. Only the latter search used the labels to choose a partition. We excluded this upper bound from method rankings. For Fig. 3f, we compared the unrounded ARI of each partition selected by the 11 criteria with the maximum for that graph. We distinguished datasets in which a criterion uniquely selected a partition with the highest ARI from those in which such a partition appeared only among tied selections. We excluded the fixed SUN and sc-SHC partitions from these counts.

### Criteria for selecting a Louvain partition

#### Graph structure and separation in expression space

Within each search we scored every candidate on the same graph at *r* = 1 and retained the highest classical modularity *Q*_1_. For four distance criteria, we used Euclidean distances in the principal component (PC) coordinates saved for scoring each dataset. We required at least two clusters and fewer clusters than cells. We maximized mean silhouette width, assigning singleton cells a width of zero, and the Calinski–Harabasz index (CH), the ratio of between-cluster to within-cluster sums of squares after adjustment for degrees of freedom.^33,44^ For each cluster the Davies–Bouldin index takes the largest ratio of the sum of two clusters’ mean distances to their respective centroids to the distance between those centroids. We minimized the mean of these maxima.^45^ We maximized the Dunn index, the shortest distance between cells in different clusters divided by the largest within-cluster diameter.^46^ Undefined ratios were excluded.

### Count models and purity

For the clustering deviation index (CDI 1.4.0), we excluded genes with at least 95% zeros and ranked the remaining genes in descending order of variance minus mean, divided by squared mean. We retained ranks through 500. To estimate size factors we used all genes, replacing zeros by 0.5 in both the numerator and the geometric mean of each gene-wise ratio. We took the median ratio per cell. We fitted negative binomial models to integer counts in clusters with at least three cells.^29^ With *g* selected genes and *K* total clusters, the penalty used *p* = 2*gK*, including clusters omitted from the likelihood. We minimized minus twice the log likelihood plus 2*p* for AIC or *p* log(*n_f_* ) for BIC, where *n_f_* counts fitted cells. We required at least one fitted cluster. For ROGUE 1.0, we maximized mean cluster purity weighted by cluster size, using the corresponding UMI or full-length protocol and requiring at least ten cells per cluster.^47^

### Classification and marker genes

Both rules required at least two clusters. We maximized SCCAF self-projection accuracy using logistic regression on normalized expression across genes (SCCAF 0.0.10).^48^ We averaged three holdouts with seeds 1, 2 and 3. For a cluster of size ℎ, the training set contained 90% for ℎ < 10, 50% for 10 ≤ ℎ ≤ 200 and 100 cells otherwise, rounding to the nearest integer with ties to even. Both sets had to contain all classes. For a score adapted from scClustViz, we compared each pair of clusters by Wilcoxon tests on genes detected in at least 10% of either cluster.^49^ We applied the Benjamini–Hochberg correction within each pair at 0.05. For each cluster we chose the comparator with the fewest significant genes, breaking ties by smaller identifier. We counted significant genes with higher mean expression on the linear scale in the focal cluster and maximized the smallest such count across clusters.

### Cluster counts, ties and ranking

#### Support for a cluster count

We adapted multiK to retain all candidate partitions with any recommended cluster count.^16^ Where applicable, we planned 100 subsamples of 80% of cells without replacement (seed 20261126). In each we reselected 2,000 variable genes, scaled expression, computed 50 PCs and used the first 30 to construct a graph with 20 neighbors, reducing these dimensions and counts for small samples. We ran Seurat Louvain from 0.05 to 2 in steps of 0.05. We applied multiK’s convex-hull rule to frequency and 1 − rPAC (consensus cutoffs 0.1 and 0.9), requiring 100 occurrences among 4,000 runs. In Tintori and Northcutt an all-singleton subsample prevented Seurat reassignment. If no count matched, multiK made no selection.

### Fixed comparisons

We ran SUN and sc-SHC once per applicable dataset and compared the same output across all settings.^25,26^ SUN used the supplied SNN graph and PC coordinates, with the default range [0, 1], initial step 0.05 and bisection tolerance 0.01. We ran sc-SHC on integer count matrices requesting 2,500 genes and 30 PCs, with a significance level of 0.05 and no batch term (seed 20261126).

We omitted sc-SHC for noninteger Paul values and for Villani transcripts per million. We omitted CDI on both inputs and ROGUE and multiK on Villani. ROGUE used the available count-scale Paul values.

### Ties and selection

We compared modularity and the maximum attainable ARI as exact fractions. For the other Fig. 3 candidate scores we used an absolute tie tolerance of 10^−1^^2^. Each different partition tied for first contributed equally to the mean ARI, irrespective of how often it occurred or how wide its intervals were. For each search, we accepted a bound in place of a full score only if the bound excluded both a win and a tie. Across 16 datasets, 11 criteria and ten search settings, 1,664 of 1,760 comparisons yielded at least one partition. We omitted the other 96 from the rankings because no partition met the criterion’s requirements.

### Rank comparisons

Rank was one plus the number of methods with strictly higher unrounded ARI. To compare two searches we ranked their common methods within each dataset and calculated Kendall’s coefficient with ties, *τ_b_*.^50^ We counted a change when any common method changed rank. Figure 3d uses methods available at all ten settings within each dataset. We ranked these again and averaged each method’s ranks across eligible datasets, first weighting datasets equally and then weighting studies equally as a sensitivity analysis. For Fig. 3e we subtracted the corresponding exhaustive ARI from each available restricted ARI and reported the smallest and largest paired differences.

### Application analyses and reproducibility

#### Retinal bipolar cells

For Fig. 4, we used the same 4,641 BC5 cells, graph and partitions as in Fig. 3.^28^ We minimized CDI–BIC over every partition for which it was defined. We also tested a rule inspired by clustering trees.^14^ For each partition with at most 101 clusters we measured its longest continuous interval of unchanged membership, using exact rational endpoints. Isolated points had length zero. We maximized this length, allowing singleton clusters but excluding the unbounded tail of 4,641 separate cells.

### Marker-guided merging

For Vink et al. (GSE143637), we matched the original 11 clusters and five published populations to 968 cells.^31^ We log-normalized counts to 10,000 per cell, selected 2,000 variable genes, scaled expression and used 20 PCs, five neighbors and 50 Annoy trees (seed 42). For Gerber et al. (GSE137870), we used 12 aligned canonical correlation dimensions and 20 exact neighbors for 673 Schwann cells at day 60.^32^ Clusters 0 and 3 defined one reference group and 1 and 2 the other.

We chose graphs and criteria retrospectively. In [0, 4] and across all nonnegative resolutions, we required 2 ≤ *K* < *n*. We maximized CH in the 20 PCs for Vink and minimized weighted normalized cut for Gerber. The latter sums each cluster’s external edge weight divided by its volume.^34^ We treated scores within 10^−1^^4^ + 10^−12^*a* of the optimum as tied, where *a* is the absolute value of the optimal score. We compared the selected memberships with those obtained on grids starting at zero with steps of 0.1, 0.01, 0.005, 0.001 and 0.0005. Each included 4. We timed search and deduplication in three single-thread runs and report the median and range. We then extended both searches to all nonnegative resolutions, reapplied CH and Ncut with the same eligibility and tie rules and recorded cluster counts and agreement with the published labels (Supplementary Fig. 5).

### Neighborhood size

We fixed the first 20 expression PCs for each of four datasets (Supplementary Note 2). At every integer *k* from 1 to 30, we rebuilt the graph and recorded the highest ARI across all resolutions. The four graphs at *k* = 1 had no edges and were excluded.

## Data and code availability

### Data availability

Supplementary Table 1 shows how the rankings changed with the sampling interval and resolution range. Supplementary Table 2 shows which criteria, if any, selected the best-matching Louvain partition in each dataset. Supplementary Table 3 lists the original studies, accession numbers, data used in each analysis and public URLs. Supplementary Data 1 lists the software versions.

### Code availability

The MML repository contains the R package and the Lean proofs (tag v0.3.1.9080, directory proofs). The code for Supplementary Fig. 7 is in experiments/cross_domain/v2 at commit fd5785f388fa3a618cfd72321fe0d2d4fdeb34e2. https://github.com/BioinfoCenterSYSMH/Modularity-Max-Cluster-Under-Louvain

### Author contributions

Junbo Wang formulated the research question, co-developed the algorithm and wrote the original draft. Guobin Li contributed to the mathematical proofs and checked that the statements formalized in Lean agreed with those in the manuscript. Yuepeng Ding co-developed the algorithm, reviewed the code and investigated applications beyond single-cell data. Junrong Chen and Gen Li provided feedback on using the software. Junrong Chen also suggested improvements to the GitHub documentation. Suijun Chen supported the establishment of the hospital’s bioinformatics GitHub organization, which hosts MML. Jianyou Liao and Maojin Liang helped define the initial research direction. Junbo Zeng, Yiqing Zheng and Maojin Liang secured funding. Guobin Li, Yuepeng Ding, Jianyou Liao, Yiqing Zheng and Maojin Liang revised the manuscript.

## Use of artificial intelligence

The authors formulated the research question, devised the solution and optimization strategies, outlined the manuscript and led its revision. They used OpenAI’s GPT models, including through Codex, to assist with programming, constructing formal proofs in Lean, drafting, translation and language editing. Google Gemini provided feedback on drafts. Guobin Li reviewed the correspondence between the formal statements and the manuscript, and Yuepeng Ding reviewed the code. The authors take responsibility for the work.

