## Supplementary Information for "Polynomial-time enumeration of Louvain clusterings across all resolution values in single-cell RNA sequencing"




| | | |
|---|---|---|
| **Fig. 1** | Reference populations in 16 single-cell datasets | S2 |
| **Fig. 2** | How resolution sampling affects the ranking of clustering criteria | S4 |
| **Fig. 3** | Agreement between rankings from sampled and exhaustive searches | S8 |
| **Fig. 4** | Sampling affects criterion rankings in Leiden | S9 |
| **Fig. 5** | Extending the resolution range leaves both selected partitions unchanged | S10 |
| **Fig. 6** | MML enumerates partitions under Seurat's Louvain rules | S11 |
| **Fig. 7** | MML enumerates Louvain partitions for handwritten digits and human activity data | S12 |
| **Note 1** | Completeness and complexity of MML | S13 |
| **Note 2** | Reference labels, graphs and supplementary analyses | S18 |
| **Table 1** | Ranking changes in Fig. 3 | S21 |
| **Table 2** | Best-matching partitions in Fig. 3f | S22 |
| **Table 3** | Data sources | S23 |



#### Separate data file

**Supplementary Data 1.** Software versions and analysis settings for each figure and benchmark.

Reference numbers throughout this supplement refer to the bibliography in the main article.

### Supplementary Fig. 1. Reference populations in 16 single-cell datasets 1/2

**Supplementary Figure 1 Reference labels in 16 benchmark datasets** 1/2

Each point is one cell. Axes are UMAP 1 (horizontal) and UMAP 2 (vertical).

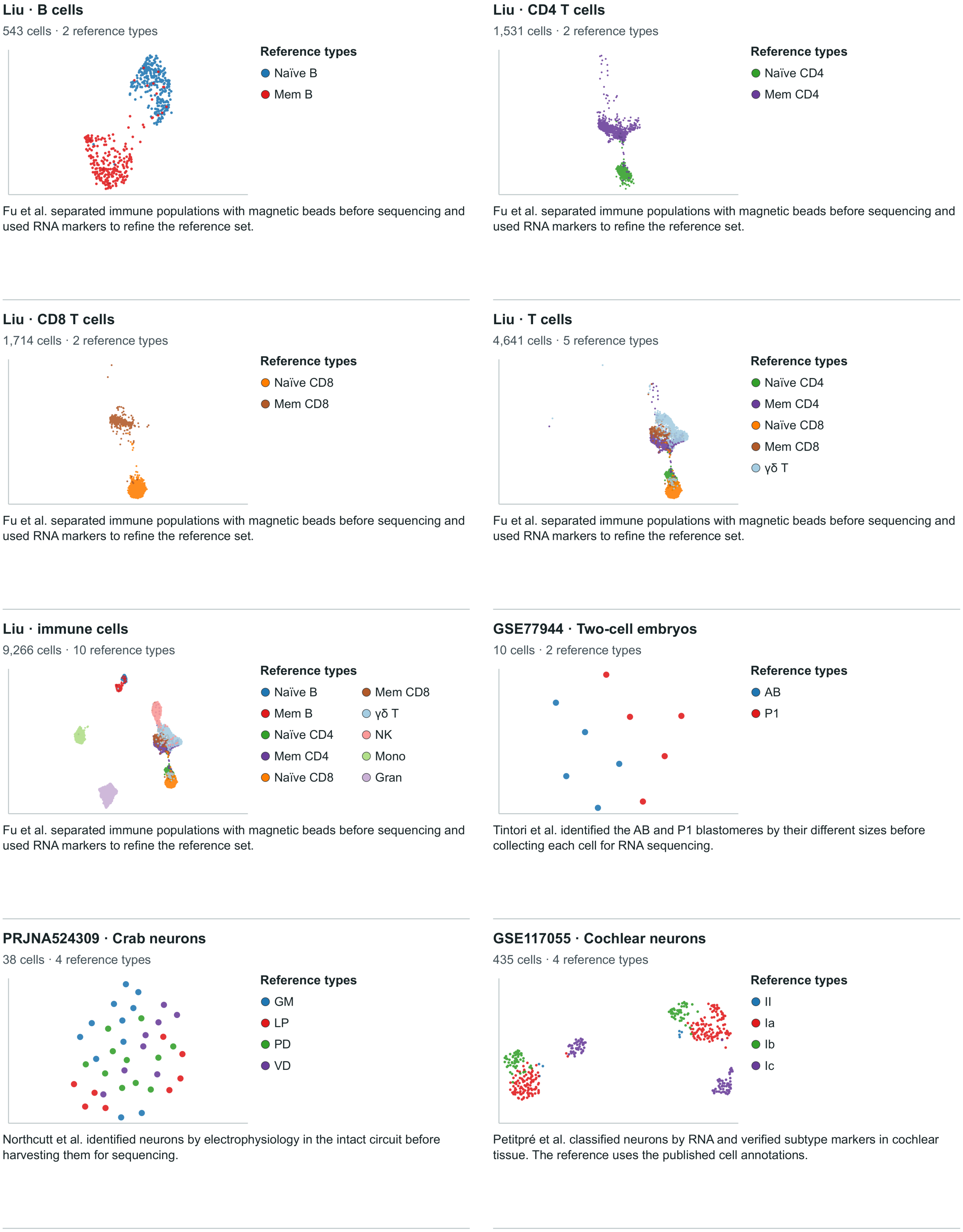

### Supplementary Fig. 1 (continued) 2/2

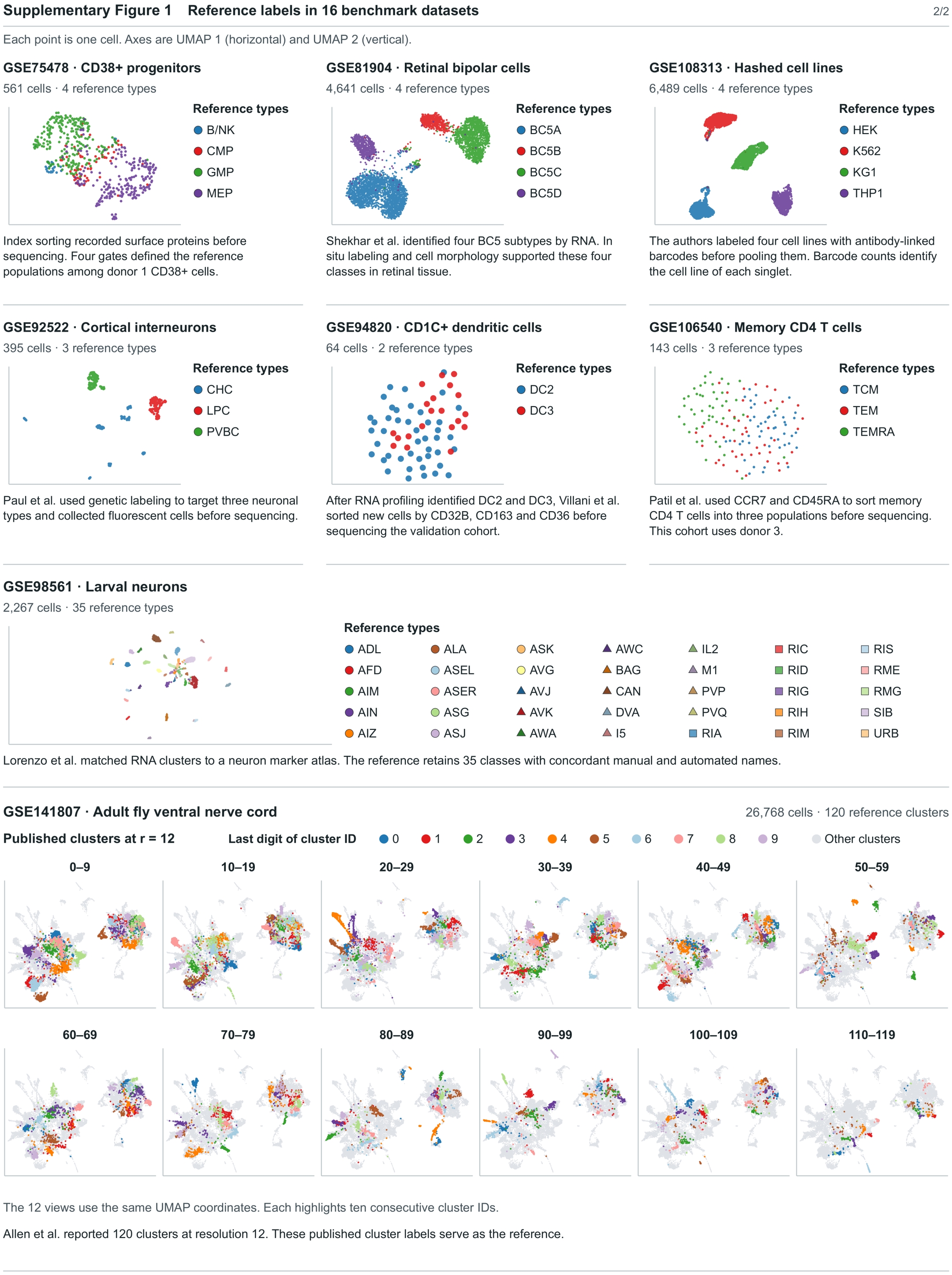


Each point represents a cell in the UMAP. Colors indicate reference groups. The five Liu immune-cell subsets overlap. Cell counts refer to each subset separately. The 12 Allen plots each highlight ten of the 120 clusters published at resolution 12. Each view shows the same 26,768 cells. We computed UMAP from 30 principal components without reference labels.

### Supplementary Fig. 2. How resolution sampling affects the ranking of clustering criteria 1/4

**Supplementary Figure 2 Resolution sampling and search limits affect criterion rankings** 1/4

**Cell = ARI** Rank 1 13 Best Louvain ARI (unranked) 0 1 — No selection NA Inapplicable

| Clustering criterion or method | Step for sampling resolution r in [0, 1] | | | | | Upper limit on resolution r (complete enumeration) | | | | | |
|---|---|---|---|---|---|---|---|---|---|---|---|
| | 0.2 | 0.1 | 0.05 | 0.01 | **0 (MML)** | 0.5 | 1 | 1.5 | 2 | 5 | **+∞ (MML)** |
| **Liu · B cells** | | | | | | | | | | | |
| Modularity | 0.831 | 0.831 | 0.824 | 0.824 | 0.824 | 0.831 | 0.824 | 0.824 | 0.824 | 0.824 | 0.824 |
| Silhouette | 0.831 | 0.831 | 0.831 | 0.831 | 0.831 | 0.831 | 0.831 | 0.831 | 0.831 | 0.831 | 0.831 |
| Calinski–Harabasz | 0.831 | 0.831 | 0.831 | 0.831 | 0.831 | 0.831 | 0.831 | 0.831 | 0.831 | 0.831 | 0.831 |
| Davies–Bouldin | 0.831 | 0.831 | 0.831 | 0.831 | 0.831 | 0.831 | 0.831 | 0.821 | 0.821 | 0.051 | 0.000 |
| Dunn | 0.829 | 0.829 | 0.828 | 0.829 | 0.829 | 0.827 | 0.829 | 0.829 | 0.829 | 0.829 | 0.000 |
| CDI–AIC | 0.831 | 0.831 | 0.831 | 0.831 | 0.831 | 0.831 | 0.831 | 0.831 | 0.831 | 0.831 | 0.831 |
| CDI–BIC | 0.000 | 0.000 | 0.000 | 0.000 | 0.000 | 0.000 | 0.000 | 0.000 | 0.000 | 0.000 | 0.000 |
| ROGUE | 0.831 | 0.831 | 0.831 | 0.831 | 0.831 | 0.831 | 0.831 | 0.462 | 0.462 | 0.462 | 0.462 |
| SCCAF | 0.824 | 0.831 | 0.831 | 0.834 | 0.834 | 0.824 | 0.834 | 0.820 | 0.820 | 0.820 | 0.820 |
| scClustViz | 0.831 | 0.831 | 0.831 | 0.831 | 0.831 | 0.831 | 0.831 | 0.831 | 0.831 | 0.831 | 0.831 |
| multiK | 0.690 | 0.710 | 0.735 | 0.753 | 0.753 | 0.662 | 0.753 | 0.759 | 0.759 | 0.759 | 0.759 |
| SUN | 0.831 | 0.831 | 0.831 | 0.831 | 0.831 | 0.831 | 0.831 | 0.831 | 0.831 | 0.831 | 0.831 |
| sc-SHC | 0.000 | 0.000 | 0.000 | 0.000 | 0.000 | 0.000 | 0.000 | 0.000 | 0.000 | 0.000 | 0.000 |
| Best Louvain ARI | 0.831 | 0.831 | 0.831 | 0.837 | 0.837 | 0.831 | 0.837 | 0.837 | 0.837 | 0.837 | 0.837 |
| **Liu · CD4 T cells** | | | | | | | | | | | |
| Modularity | 0.582 | 0.580 | 0.580 | 0.580 | 0.580 | 0.582 | 0.580 | 0.580 | 0.580 | 0.580 | 0.580 |
| Silhouette | 0.930 | 0.930 | 0.933 | 0.933 | 0.933 | 0.933 | 0.933 | 0.933 | 0.933 | 0.933 | 0.933 |
| Calinski–Harabasz | 0.930 | 0.941 | 0.946 | 0.946 | 0.946 | 0.946 | 0.946 | 0.946 | 0.946 | 0.946 | 0.946 |
| Davies–Bouldin | 0.930 | 0.930 | 0.933 | 0.933 | 0.933 | 0.933 | 0.933 | 0.933 | 0.933 | 0.933 | 0.000 |
| Dunn | 0.930 | 0.930 | 0.932 | 0.932 | 0.932 | 0.932 | 0.932 | 0.932 | 0.932 | 0.932 | 0.000 |
| CDI–AIC | 0.577 | 0.577 | 0.577 | 0.577 | 0.577 | 0.582 | 0.577 | 0.577 | 0.577 | 0.577 | 0.577 |
| CDI–BIC | 0.000 | 0.941 | 0.946 | 0.946 | 0.946 | 0.946 | 0.946 | 0.946 | 0.946 | 0.946 | 0.946 |
| ROGUE | 0.582 | 0.580 | 0.580 | 0.580 | 0.580 | 0.582 | 0.580 | 0.580 | 0.357 | 0.181 | 0.181 |
| SCCAF | 0.930 | 0.930 | 0.933 | 0.933 | 0.933 | 0.933 | 0.933 | 0.933 | 0.933 | 0.933 | 0.933 |
| scClustViz | 0.591 | 0.941 | 0.941 | 0.941 | 0.941 | 0.941 | 0.941 | 0.941 | 0.941 | 0.941 | 0.941 |
| multiK | 0.930 | 0.935 | 0.937 | 0.937 | 0.937 | 0.937 | 0.937 | 0.937 | 0.937 | 0.937 | 0.937 |
| SUN | 0.592 | 0.592 | 0.592 | 0.592 | 0.592 | 0.592 | 0.592 | 0.592 | 0.592 | 0.592 | 0.592 |
| sc-SHC | 0.496 | 0.496 | 0.496 | 0.496 | 0.496 | 0.496 | 0.496 | 0.496 | 0.496 | 0.496 | 0.496 |
| Best Louvain ARI | 0.930 | 0.941 | 0.946 | 0.946 | 0.946 | 0.946 | 0.946 | 0.946 | 0.946 | 0.946 | 0.946 |
| **Liu · CD8 T cells** | | | | | | | | | | | |
| Modularity | 0.510 | 0.510 | 0.510 | 0.510 | 0.510 | 0.988 | 0.510 | 0.510 | 0.510 | 0.510 | 0.510 |
| Silhouette | 0.937 | 0.937 | 0.937 | 0.937 | 0.937 | 0.986 | 0.937 | 0.937 | 0.937 | 0.937 | 0.937 |
| Calinski–Harabasz | 0.988 | 0.988 | 0.988 | 0.988 | 0.988 | 0.988 | 0.988 | 0.988 | 0.988 | 0.988 | 0.988 |
| Davies–Bouldin | 0.986 | 0.986 | 0.986 | 0.986 | 0.986 | 0.986 | 0.986 | 0.986 | 0.986 | 0.986 | 0.000 |
| Dunn | 0.937 | 0.936 | 0.936 | 0.936 | 0.936 | 0.987 | 0.936 | 0.936 | 0.936 | 0.936 | 0.936 |
| CDI–AIC | 0.937 | 0.936 | 0.936 | 0.936 | 0.936 | 0.988 | 0.936 | 0.936 | 0.936 | 0.936 | 0.936 |
| CDI–BIC | 0.988 | 0.988 | 0.988 | 0.988 | 0.988 | 0.988 | 0.988 | 0.988 | 0.988 | 0.988 | 0.988 |
| ROGUE | 0.937 | 0.937 | 0.937 | 0.511 | 0.514 | 0.986 | 0.514 | 0.374 | 0.274 | 0.065 | 0.065 |
| SCCAF | 0.987 | 0.987 | 0.987 | 0.987 | 0.987 | 0.987 | 0.987 | 0.987 | 0.987 | 0.987 | 0.987 |
| scClustViz | 0.987 | 0.987 | 0.987 | 0.987 | 0.987 | 0.987 | 0.987 | 0.987 | 0.987 | 0.987 | 0.987 |
| multiK | 0.987 | 0.987 | 0.987 | 0.987 | 0.987 | 0.987 | 0.987 | 0.987 | 0.987 | 0.987 | 0.987 |
| SUN | 0.988 | 0.988 | 0.988 | 0.988 | 0.988 | 0.988 | 0.988 | 0.988 | 0.988 | 0.988 | 0.988 |
| sc-SHC | 0.960 | 0.960 | 0.960 | 0.960 | 0.960 | 0.960 | 0.960 | 0.960 | 0.960 | 0.960 | 0.960 |
| Best Louvain ARI | 0.988 | 0.988 | 0.988 | 0.988 | 0.988 | 0.988 | 0.988 | 0.988 | 0.988 | 0.988 | 0.988 |
| **Liu · T cells** | | | | | | | | | | | |
| Modularity | 0.313 | 0.313 | 0.313 | 0.312 | 0.312 | 0.463 | 0.312 | 0.312 | 0.312 | 0.312 | 0.312 |
| Silhouette | 0.702 | 0.636 | 0.636 | 0.381 | 0.381 | 0.381 | 0.381 | 0.381 | 0.381 | 0.381 | 0.381 |
| Calinski–Harabasz | 0.702 | 0.636 | 0.636 | 0.381 | 0.381 | 0.381 | 0.381 | 0.381 | 0.381 | 0.381 | 0.381 |
| Davies–Bouldin | 0.702 | 0.636 | 0.636 | 0.381 | 0.381 | 0.381 | 0.381 | 0.381 | 0.381 | 0.381 | 0.000 |
| Dunn | 0.702 | 0.669 | 0.719 | 0.381 | 0.381 | 0.381 | 0.381 | 0.381 | 0.381 | 0.381 | 0.000 |
| CDI–AIC | 0.702 | 0.702 | 0.702 | 0.699 | 0.699 | 0.699 | 0.699 | 0.699 | 0.699 | 0.699 | 0.699 |
| CDI–BIC | 0.702 | 0.636 | 0.636 | 0.381 | 0.381 | 0.381 | 0.381 | 0.381 | 0.381 | 0.381 | 0.381 |
| ROGUE | 0.313 | 0.389 | 0.389 | 0.389 | 0.389 | 0.463 | 0.389 | 0.223 | 0.214 | 0.115 | 0.054 |
| SCCAF | 0.702 | 0.636 | 0.820 | 0.381 | 0.381 | 0.381 | 0.381 | 0.381 | 0.381 | 0.381 | 0.381 |
| scClustViz | 0.702 | 0.669 | 0.719 | 0.381 | 0.381 | 0.381 | 0.381 | 0.381 | 0.381 | 0.381 | 0.381 |
| multiK | 0.702 | 0.702 | 0.603 | 0.581 | 0.587 | 0.587 | 0.587 | 0.587 | 0.587 | 0.587 | 0.587 |
| SUN | 0.379 | 0.379 | 0.379 | 0.379 | 0.379 | 0.379 | 0.379 | 0.379 | 0.379 | 0.379 | 0.379 |
| sc-SHC | 0.394 | 0.394 | 0.394 | 0.394 | 0.394 | 0.394 | 0.394 | 0.394 | 0.394 | 0.394 | 0.394 |
| Best Louvain ARI | 0.702 | 0.702 | 0.820 | 0.820 | 0.820 | 0.820 | 0.820 | 0.820 | 0.820 | 0.820 | 0.820 |

### Supplementary Fig. 2 (continued) 2/4

**Supplementary Figure 2 Resolution sampling and search limits affect criterion rankings** 2/4

**Cell = ARI** Rank 1 – 13 Best Louvain ARI (unranked) 0 – 1 — No selection NA Inapplicable

| Clustering criterion or method | Step for sampling resolution r in [0, 1] | | | | | Upper limit on resolution r (complete enumeration) | | | | | |
|---|---|---|---|---|---|---|---|---|---|---|---|
| | 0.2 | 0.1 | 0.05 | 0.01 | **0 (MML)** | 0.5 | 1 | 1.5 | 2 | 5 | **+∞ (MML)** |
| **Liu · immune cells** | | | | | | | | | | | |
| Modularity | 0.746 | 0.746 | 0.746 | 0.746 | 0.746 | 0.824 | 0.746 | 0.746 | 0.746 | 0.746 | 0.746 |
| Silhouette | 0.792 | 0.701 | 0.702 | 0.701 | 0.321 | 0.321 | 0.321 | 0.321 | 0.321 | 0.321 | 0.321 |
| Calinski–Harabasz | 0.788 | 0.701 | 0.702 | 0.549 | 0.321 | 0.321 | 0.321 | 0.321 | 0.321 | 0.321 | 0.321 |
| Davies–Bouldin | 0.788 | 0.701 | 0.702 | 0.549 | 0.321 | 0.321 | 0.321 | 0.321 | 0.321 | 0.321 | 0.000 |
| Dunn | 0.790 | 0.799 | 0.804 | 0.809 | 0.036 | 0.036 | 0.036 | 0.036 | 0.036 | 0.036 | 0.000 |
| CDI–AIC | 0.746 | 0.746 | 0.748 | 0.748 | 0.748 | 0.824 | 0.748 | 0.709 | 0.611 | 0.503 | 0.503 |
| CDI–BIC | 0.788 | 0.701 | 0.702 | 0.830 | 0.830 | 0.830 | 0.830 | 0.830 | 0.830 | 0.830 | 0.830 |
| ROGUE | 0.746 | 0.746 | 0.746 | 0.746 | 0.746 | 0.824 | 0.746 | 0.711 | 0.633 | 0.398 | 0.125 |
| SCCAF | 0.788 | 0.701 | 0.702 | 0.507 | 0.036 | 0.036 | 0.036 | 0.036 | 0.036 | 0.036 | 0.036 |
| scClustViz | 0.792 | 0.701 | 0.702 | 0.507 | 0.210 | 0.210 | 0.210 | 0.210 | 0.210 | 0.210 | 0.210 |
| multiK | — | 0.701 | 0.701 | 0.701 | 0.701 | 0.701 | 0.701 | 0.704 | 0.704 | 0.704 | 0.704 |
| SUN | 0.793 | 0.793 | 0.793 | 0.793 | 0.793 | 0.793 | 0.793 | 0.793 | 0.793 | 0.793 | 0.793 |
| sc-SHC | 0.646 | 0.646 | 0.646 | 0.646 | 0.646 | 0.646 | 0.646 | 0.646 | 0.646 | 0.646 | 0.646 |
| Best Louvain ARI | 0.872 | 0.872 | 0.872 | 0.872 | 0.872 | 0.830 | 0.872 | 0.872 | 0.872 | 0.872 | 0.872 |
| **GSE77944 · Two-cell embryos** | | | | | | | | | | | |
| Modularity | 0.722 | 0.722 | 0.722 | 0.722 | 0.722 | 0.597 | 0.722 | 0.722 | 0.722 | 0.722 | 0.722 |
| Silhouette | 1.000 | 1.000 | 1.000 | 1.000 | 1.000 | 0.597 | 1.000 | 1.000 | 1.000 | 1.000 | 1.000 |
| Calinski–Harabasz | 1.000 | 1.000 | 1.000 | 1.000 | 1.000 | 0.597 | 1.000 | 0.438 | 0.438 | 0.438 | 0.438 |
| Davies–Bouldin | 0.722 | 0.722 | 0.722 | 0.722 | 0.722 | 0.597 | 0.722 | 0.438 | 0.217 | 0.055 | 0.055 |
| Dunn | 0.597 | 0.597 | 0.597 | 0.597 | 0.597 | 0.597 | 0.597 | 0.597 | 0.597 | 0.083 | 0.083 |
| CDI–AIC | 0.000 | 0.000 | 0.000 | 0.000 | 0.000 | 0.000 | 0.000 | 0.000 | 0.000 | 0.000 | 0.000 |
| CDI–BIC | 0.000 | 0.000 | 0.000 | 0.000 | 0.000 | 0.000 | 0.000 | 0.000 | 0.426 | 0.426 | 0.426 |
| ROGUE | 0.000 | 0.000 | 0.000 | 0.000 | 0.000 | 0.000 | 0.000 | 0.000 | 0.000 | 0.000 | 0.000 |
| SCCAF | 1.000 | 1.000 | 1.000 | 1.000 | 1.000 | — | 1.000 | 1.000 | 1.000 | 1.000 | 1.000 |
| scClustViz | 0.773 | 0.773 | 0.773 | 0.773 | 0.773 | 0.597 | 0.773 | 0.689 | 0.534 | 0.407 | 0.370 |
| multiK | — | — | — | — | — | — | — | — | — | — | — |
| SUN | 1.000 | 1.000 | 1.000 | 1.000 | 1.000 | 1.000 | 1.000 | 1.000 | 1.000 | 1.000 | 1.000 |
| sc-SHC | 0.000 | 0.000 | 0.000 | 0.000 | 0.000 | 0.000 | 0.000 | 0.000 | 0.000 | 0.000 | 0.000 |
| Best Louvain ARI | 1.000 | 1.000 | 1.000 | 1.000 | 1.000 | 0.597 | 1.000 | 1.000 | 1.000 | 1.000 | 1.000 |
| **PRJNA524309 · Crab neurons** | | | | | | | | | | | |
| Modularity | 0.734 | 0.734 | 0.734 | 0.734 | 0.734 | 0.851 | 0.734 | 0.734 | 0.734 | 0.734 | 0.734 |
| Silhouette | 0.930 | 0.420 | 0.420 | 0.420 | 0.420 | 0.420 | 0.420 | 0.420 | 0.420 | 0.420 | 0.420 |
| Calinski–Harabasz | 0.930 | 0.930 | 0.930 | 0.930 | 0.930 | 0.930 | 0.930 | 0.930 | 0.930 | 0.930 | 0.009 |
| Davies–Bouldin | 0.734 | 0.734 | 0.734 | 0.734 | 0.734 | 0.930 | 0.734 | 0.734 | 0.549 | 0.313 | 0.009 |
| Dunn | 0.835 | 0.835 | 0.835 | 0.835 | 0.835 | 0.835 | 0.835 | 0.835 | 0.835 | 0.530 | 0.009 |
| CDI–AIC | 0.000 | 0.000 | 0.000 | 0.000 | 0.000 | 0.000 | 0.000 | 0.000 | 0.000 | 0.000 | 0.000 |
| CDI–BIC | 0.000 | 0.000 | 0.000 | 0.000 | 0.000 | 0.000 | 0.000 | 0.000 | 0.000 | 0.000 | 0.000 |
| ROGUE | 0.741 | 0.741 | 0.741 | 0.741 | 0.741 | 0.741 | 0.741 | 0.741 | 0.741 | 0.741 | 0.741 |
| SCCAF | 0.930 | 0.420 | 0.420 | 0.420 | 0.420 | 0.420 | 0.420 | 0.420 | 0.420 | 0.420 | 0.420 |
| scClustViz | 0.814 | 0.735 | 0.735 | 0.735 | 0.735 | 0.735 | 0.735 | 0.735 | 0.664 | 0.525 | 0.309 |
| multiK | — | — | — | — | — | — | — | — | — | — | — |
| SUN | 0.930 | 0.930 | 0.930 | 0.930 | 0.930 | 0.930 | 0.930 | 0.930 | 0.930 | 0.930 | 0.930 |
| sc-SHC | 0.000 | 0.000 | 0.000 | 0.000 | 0.000 | 0.000 | 0.000 | 0.000 | 0.000 | 0.000 | 0.000 |
| Best Louvain ARI | 0.930 | 0.930 | 0.930 | 0.930 | 0.930 | 0.930 | 0.930 | 0.930 | 0.930 | 0.930 | 0.930 |
| **GSE117055 · Cochlear neurons** | | | | | | | | | | | |
| Modularity | 0.483 | 0.483 | 0.483 | 0.483 | 0.483 | 0.613 | 0.483 | 0.483 | 0.483 | 0.483 | 0.483 |
| Silhouette | 0.873 | 0.873 | 0.873 | 0.526 | 0.526 | 0.526 | 0.526 | 0.526 | 0.526 | 0.526 | 0.526 |
| Calinski–Harabasz | 0.873 | 0.873 | 0.873 | 0.873 | 0.873 | 0.873 | 0.873 | 0.873 | 0.873 | 0.873 | 0.873 |
| Davies–Bouldin | 0.873 | 0.873 | 0.873 | 0.873 | 0.873 | 0.873 | 0.873 | 0.873 | 0.873 | 0.873 | 0.000 |
| Dunn | 0.865 | 0.865 | 0.865 | 0.526 | 0.526 | 0.526 | 0.526 | 0.526 | 0.526 | 0.526 | 0.000 |
| CDI–AIC | 0.000 | 0.000 | 0.000 | 0.526 | 0.526 | 0.526 | 0.526 | 0.526 | 0.526 | 0.526 | 0.526 |
| CDI–BIC | 0.000 | 0.000 | 0.000 | 0.000 | 0.000 | 0.000 | 0.000 | 0.000 | 0.000 | 0.000 | 0.000 |
| ROGUE | 0.857 | 0.857 | 0.857 | 0.857 | 0.857 | 0.857 | 0.857 | 0.857 | 0.857 | 0.857 | 0.857 |
| SCCAF | 0.857 | 0.857 | 0.857 | 0.526 | 0.526 | 0.526 | 0.526 | 0.526 | 0.526 | 0.526 | 0.526 |
| scClustViz | 0.865 | 0.865 | 0.865 | 0.526 | 0.526 | 0.526 | 0.526 | 0.526 | 0.526 | 0.526 | 0.526 |
| multiK | 0.700 | 0.654 | 0.654 | 0.627 | 0.627 | 0.743 | 0.627 | 0.627 | 0.627 | 0.627 | 0.627 |
| SUN | 0.615 | 0.615 | 0.615 | 0.615 | 0.615 | 0.615 | 0.615 | 0.615 | 0.615 | 0.615 | 0.615 |
| sc-SHC | 0.258 | 0.258 | 0.258 | 0.258 | 0.258 | 0.258 | 0.258 | 0.258 | 0.258 | 0.258 | 0.258 |
| Best Louvain ARI | 0.873 | 0.873 | 0.873 | 0.873 | 0.873 | 0.873 | 0.873 | 0.873 | 0.873 | 0.873 | 0.873 |

### Supplementary Fig. 2 (continued) 3/4

**Supplementary Figure 2 Resolution sampling and search limits affect criterion rankings** 3/4

**Cell = ARI** Rank 1 13 Best Louvain ARI (unranked) 0 1 — No selection NA Inapplicable

| Clustering criterion or method | Step for sampling resolution r in [0, 1] | | | | | Upper limit on resolution r (complete enumeration) | | | | | |
|---|---|---|---|---|---|---|---|---|---|---|---|
| | 0.2 | 0.1 | 0.05 | 0.01 | **0 (MML)** | 0.5 | 1 | 1.5 | 2 | 5 | **+∞ (MML)** |
| **GSE75478 · CD38+ progenitors** | | | | | | | | | | | |
| Modularity | 0.307 | 0.307 | 0.307 | 0.307 | 0.307 | 0.406 | 0.307 | 0.307 | 0.307 | 0.307 | 0.307 |
| Silhouette | 0.407 | 0.565 | 0.565 | 0.565 | 0.565 | 0.565 | 0.565 | 0.565 | 0.565 | 0.565 | 0.565 |
| Calinski–Harabasz | 0.682 | 0.565 | 0.503 | 0.503 | 0.503 | 0.503 | 0.503 | 0.503 | 0.503 | 0.503 | 0.503 |
| Davies–Bouldin | 0.682 | 0.548 | 0.548 | 0.548 | 0.548 | 0.548 | 0.548 | 0.548 | 0.548 | 0.548 | 0.000 |
| Dunn | 0.407 | 0.565 | 0.534 | 0.534 | 0.534 | 0.534 | 0.534 | 0.534 | 0.534 | 0.534 | 0.000 |
| CDI–AIC | 0.407 | 0.406 | 0.406 | 0.406 | 0.406 | 0.406 | 0.406 | 0.406 | 0.406 | 0.406 | 0.406 |
| CDI–BIC | 0.000 | 0.000 | 0.000 | 0.000 | 0.000 | 0.000 | 0.000 | 0.000 | 0.000 | 0.000 | 0.000 |
| ROGUE | 0.307 | 0.307 | 0.307 | 0.307 | 0.307 | 0.406 | 0.307 | 0.264 | 0.204 | 0.135 | 0.135 |
| SCCAF | 0.682 | 0.565 | 0.503 | 0.503 | 0.503 | 0.503 | 0.503 | 0.503 | 0.503 | 0.503 | 0.503 |
| scClustViz | 0.544 | 0.565 | 0.503 | 0.503 | 0.503 | 0.503 | 0.503 | 0.503 | 0.503 | 0.503 | 0.503 |
| multiK | — | — | 0.503 | 0.503 | 0.503 | 0.503 | 0.503 | 0.395 | 0.395 | 0.395 | 0.395 |
| SUN | 0.401 | 0.401 | 0.401 | 0.401 | 0.401 | 0.401 | 0.401 | 0.401 | 0.401 | 0.401 | 0.401 |
| sc-SHC | 0.218 | 0.218 | 0.218 | 0.218 | 0.218 | 0.218 | 0.218 | 0.218 | 0.218 | 0.218 | 0.218 |
| Best Louvain ARI | 0.682 | 0.682 | 0.682 | 0.682 | 0.682 | 0.682 | 0.682 | 0.682 | 0.682 | 0.682 | 0.682 |
| **GSE81904 · Retinal bipolar cells** | | | | | | | | | | | |
| Modularity | 0.668 | 0.668 | 0.668 | 0.559 | 0.558 | 0.671 | 0.558 | 0.558 | 0.558 | 0.558 | 0.558 |
| Silhouette | 0.933 | 0.933 | 0.933 | 0.933 | 0.814 | 0.814 | 0.814 | 0.814 | 0.814 | 0.814 | 0.814 |
| Calinski–Harabasz | 0.933 | 0.934 | 0.824 | 0.627 | 0.627 | 0.627 | 0.627 | 0.627 | 0.627 | 0.627 | 0.627 |
| Davies–Bouldin | 0.933 | 0.933 | 0.824 | 0.930 | 0.814 | 0.814 | 0.814 | 0.814 | 0.814 | 0.814 | 0.000 |
| Dunn | 0.932 | 0.932 | 0.933 | 0.933 | 0.933 | 0.933 | 0.933 | 0.933 | 0.933 | 0.933 | 0.000 |
| CDI–AIC | 0.562 | 0.562 | 0.562 | 0.563 | 0.563 | 0.671 | 0.563 | 0.483 | 0.402 | 0.402 | 0.402 |
| CDI–BIC | 0.933 | 0.934 | 0.824 | 0.824 | 0.824 | 0.824 | 0.824 | 0.824 | 0.824 | 0.824 | 0.824 |
| ROGUE | 0.562 | 0.562 | 0.562 | 0.562 | 0.562 | 0.824 | 0.562 | 0.482 | 0.378 | 0.172 | 0.084 |
| SCCAF | 0.931 | 0.931 | 0.824 | 0.627 | 0.627 | 0.627 | 0.627 | 0.627 | 0.627 | 0.627 | 0.627 |
| scClustViz | 0.932 | 0.867 | 0.824 | 0.627 | 0.627 | 0.627 | 0.627 | 0.627 | 0.627 | 0.627 | 0.627 |
| multiK | 0.809 | 0.806 | 0.774 | 0.736 | 0.678 | 0.867 | 0.678 | 0.588 | 0.588 | 0.588 | 0.588 |
| SUN | 0.930 | 0.930 | 0.930 | 0.930 | 0.930 | 0.930 | 0.930 | 0.930 | 0.930 | 0.930 | 0.930 |
| sc-SHC | 0.500 | 0.500 | 0.500 | 0.500 | 0.500 | 0.500 | 0.500 | 0.500 | 0.500 | 0.500 | 0.500 |
| Best Louvain ARI | 0.933 | 0.934 | 0.934 | 0.934 | 0.939 | 0.939 | 0.939 | 0.939 | 0.939 | 0.939 | 0.939 |
| **GSE108313 · Hashed cell lines** | | | | | | | | | | | |
| Modularity | 0.539 | 0.539 | 0.539 | 0.539 | 0.539 | 0.810 | 0.539 | 0.510 | 0.510 | 0.510 | 0.510 |
| Silhouette | 0.875 | 0.930 | 0.930 | 0.979 | 0.979 | 0.979 | 0.979 | 0.979 | 0.979 | 0.979 | 0.979 |
| Calinski–Harabasz | 0.875 | 0.930 | 0.930 | 0.979 | 0.979 | 0.979 | 0.979 | 0.979 | 0.979 | 0.979 | 0.979 |
| Davies–Bouldin | 0.875 | 0.930 | 0.947 | 0.979 | 0.979 | 0.979 | 0.979 | 0.979 | 0.979 | 0.979 | 0.000 |
| Dunn | 0.869 | 0.883 | 0.896 | 0.888 | 0.885 | 0.885 | 0.885 | 0.885 | 0.885 | 0.885 | 0.000 |
| CDI–AIC | 0.539 | 0.539 | 0.539 | 0.539 | 0.539 | 0.844 | 0.539 | 0.494 | 0.345 | 0.257 | 0.257 |
| CDI–BIC | 0.875 | 0.875 | 0.875 | 0.875 | 0.875 | 0.875 | 0.875 | 0.875 | 0.875 | 0.875 | 0.875 |
| ROGUE | 0.586 | 0.586 | 0.586 | 0.588 | 0.588 | 0.845 | 0.588 | 0.495 | 0.340 | 0.177 | 0.103 |
| SCCAF | 0.875 | 0.930 | 0.947 | 0.979 | 0.685 | 0.685 | 0.685 | 0.685 | 0.685 | 0.685 | 0.685 |
| scClustViz | 0.875 | 0.902 | 0.902 | 0.979 | 0.303 | 0.303 | 0.303 | 0.303 | 0.303 | 0.303 | 0.303 |
| multiK | 0.875 | 0.875 | 0.875 | 0.875 | 0.875 | 0.875 | 0.875 | 0.520 | 0.517 | 0.517 | 0.517 |
| SUN | 0.864 | 0.864 | 0.864 | 0.864 | 0.864 | 0.864 | 0.864 | 0.864 | 0.864 | 0.864 | 0.864 |
| sc-SHC | 0.813 | 0.813 | 0.813 | 0.813 | 0.813 | 0.813 | 0.813 | 0.813 | 0.813 | 0.813 | 0.813 |
| Best Louvain ARI | 0.875 | 0.930 | 0.947 | 0.979 | 0.979 | 0.979 | 0.979 | 0.979 | 0.979 | 0.979 | 0.979 |
| **GSE92522 · Cortical interneurons** | | | | | | | | | | | |
| Modularity | 0.732 | 0.732 | 0.732 | 0.732 | 0.732 | 0.880 | 0.732 | 0.732 | 0.732 | 0.732 | 0.732 |
| Silhouette | 0.880 | 0.880 | 0.880 | 0.880 | 0.880 | 0.880 | 0.880 | 0.880 | 0.880 | 0.880 | 0.880 |
| Calinski–Harabasz | 0.582 | 0.582 | 0.582 | 0.582 | 0.582 | 0.582 | 0.582 | 0.582 | 0.582 | 0.582 | 0.582 |
| Davies–Bouldin | 0.582 | 0.582 | 0.582 | 0.582 | 0.582 | 0.582 | 0.582 | 0.582 | 0.582 | 0.582 | 0.000 |
| Dunn | 0.791 | 0.791 | 0.791 | 0.830 | 0.830 | 0.830 | 0.830 | 0.830 | 0.830 | 0.830 | 0.830 |
| CDI–AIC | — | — | — | — | — | — | — | — | — | — | — |
| CDI–BIC | — | — | — | — | — | — | — | — | — | — | — |
| ROGUE | 0.732 | 0.732 | 0.732 | 0.732 | 0.732 | 0.880 | 0.732 | 0.670 | 0.467 | 0.349 | 0.349 |
| SCCAF | 0.791 | 0.791 | 0.791 | 0.791 | 0.791 | 0.791 | 0.791 | 0.791 | 0.791 | 0.791 | 0.791 |
| scClustViz | 0.582 | 0.582 | 0.582 | 0.582 | 0.582 | 0.582 | 0.582 | 0.582 | 0.582 | 0.582 | 0.582 |
| multiK | 1.000 | 1.000 | 1.000 | 0.954 | 0.954 | 0.954 | 0.954 | 0.954 | 0.954 | 0.954 | 0.954 |
| SUN | 0.880 | 0.880 | 0.880 | 0.880 | 0.880 | 0.880 | 0.880 | 0.880 | 0.880 | 0.880 | 0.880 |
| sc-SHC | NA | NA | NA | NA | NA | NA | NA | NA | NA | NA | NA |
| Best Louvain ARI | 1.000 | 1.000 | 1.000 | 1.000 | 1.000 | 1.000 | 1.000 | 1.000 | 1.000 | 1.000 | 1.000 |

### Supplementary Fig. 2 (continued) 4/4

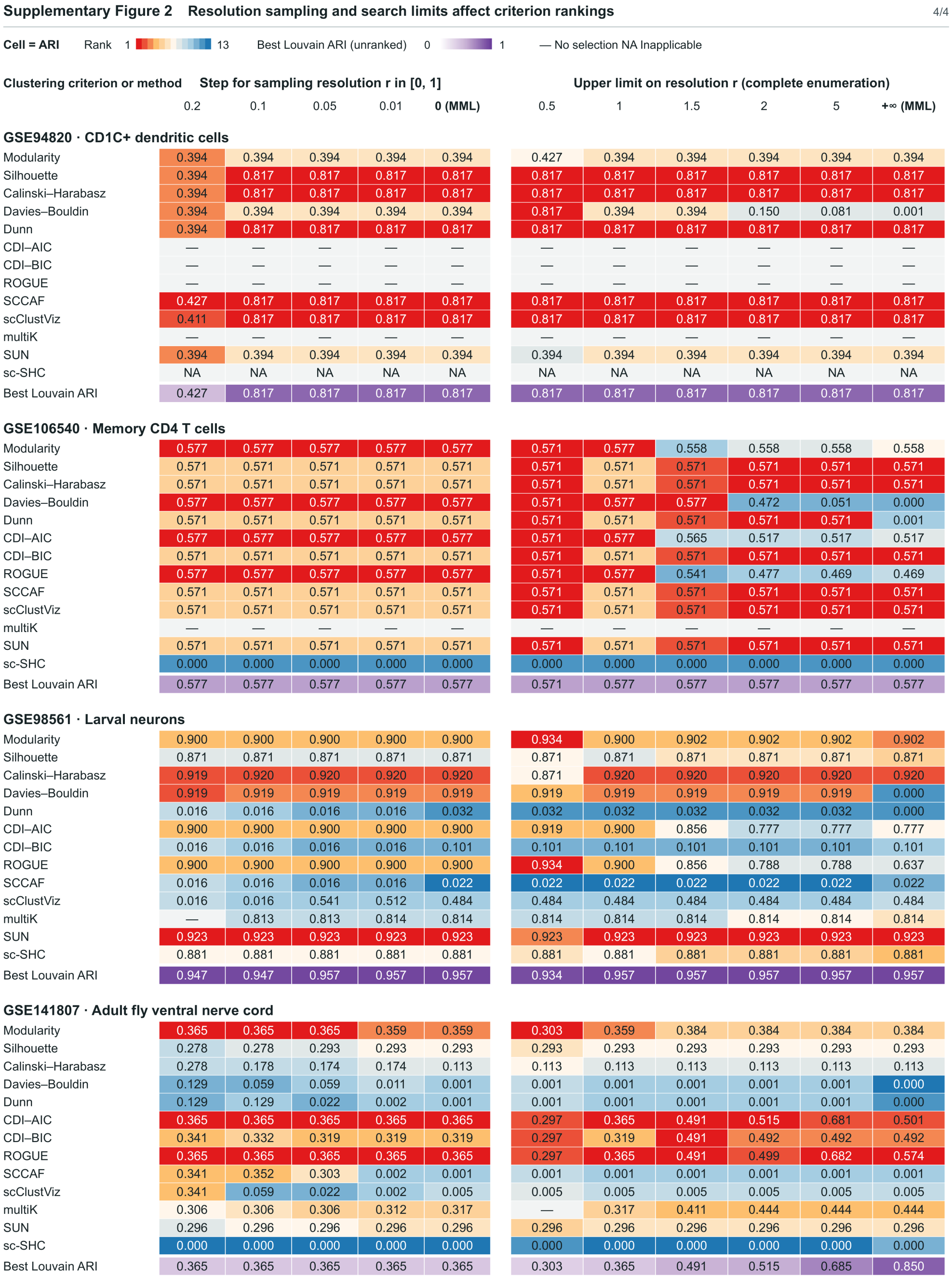

**Supplementary Figure 2 Resolution sampling and search limits affect criterion rankings** 4/4

**Cell = ARI** Rank 1 13 Best Louvain ARI (unranked) 0 1 — No selection NA Inapplicable

| Clustering criterion or method | Step for sampling resolution r in [0, 1] | | | | | Upper limit on resolution r (complete enumeration) | | | | | |
|---|---|---|---|---|---|---|---|---|---|---|---|
| | 0.2 | 0.1 | 0.05 | 0.01 | **0 (MML)** | 0.5 | 1 | 1.5 | 2 | 5 | **+∞ (MML)** |
| **GSE94820 · CD1C+ dendritic cells** | | | | | | | | | | | |
| Modularity | 0.394 | 0.394 | 0.394 | 0.394 | 0.394 | 0.427 | 0.394 | 0.394 | 0.394 | 0.394 | 0.394 |
| Silhouette | 0.394 | 0.817 | 0.817 | 0.817 | 0.817 | 0.817 | 0.817 | 0.817 | 0.817 | 0.817 | 0.817 |
| Calinski–Harabasz | 0.394 | 0.817 | 0.817 | 0.817 | 0.817 | 0.817 | 0.817 | 0.817 | 0.817 | 0.817 | 0.817 |
| Davies–Bouldin | 0.394 | 0.394 | 0.394 | 0.394 | 0.394 | 0.817 | 0.394 | 0.394 | 0.150 | 0.081 | 0.001 |
| Dunn | 0.394 | 0.817 | 0.817 | 0.817 | 0.817 | 0.817 | 0.817 | 0.817 | 0.817 | 0.817 | 0.817 |
| CDI–AIC | — | — | — | — | — | — | — | — | — | — | — |
| CDI–BIC | — | — | — | — | — | — | — | — | — | — | — |
| ROGUE | — | — | — | — | — | — | — | — | — | — | — |
| SCCAF | 0.427 | 0.817 | 0.817 | 0.817 | 0.817 | 0.817 | 0.817 | 0.817 | 0.817 | 0.817 | 0.817 |
| scClustViz | 0.411 | 0.817 | 0.817 | 0.817 | 0.817 | 0.817 | 0.817 | 0.817 | 0.817 | 0.817 | 0.817 |
| multiK | — | — | — | — | — | — | — | — | — | — | — |
| SUN | 0.394 | 0.394 | 0.394 | 0.394 | 0.394 | 0.394 | 0.394 | 0.394 | 0.394 | 0.394 | 0.394 |
| sc-SHC | NA | NA | NA | NA | NA | NA | NA | NA | NA | NA | NA |
| Best Louvain ARI | 0.427 | 0.817 | 0.817 | 0.817 | 0.817 | 0.817 | 0.817 | 0.817 | 0.817 | 0.817 | 0.817 |
| **GSE106540 · Memory CD4 T cells** | | | | | | | | | | | |
| Modularity | 0.577 | 0.577 | 0.577 | 0.577 | 0.577 | 0.571 | 0.577 | 0.558 | 0.558 | 0.558 | 0.558 |
| Silhouette | 0.571 | 0.571 | 0.571 | 0.571 | 0.571 | 0.571 | 0.571 | 0.571 | 0.571 | 0.571 | 0.571 |
| Calinski–Harabasz | 0.571 | 0.571 | 0.571 | 0.571 | 0.571 | 0.571 | 0.571 | 0.571 | 0.571 | 0.571 | 0.571 |
| Davies–Bouldin | 0.577 | 0.577 | 0.577 | 0.577 | 0.577 | 0.571 | 0.577 | 0.577 | 0.472 | 0.051 | 0.000 |
| Dunn | 0.571 | 0.571 | 0.571 | 0.571 | 0.571 | 0.571 | 0.571 | 0.571 | 0.571 | 0.571 | 0.001 |
| CDI–AIC | 0.577 | 0.577 | 0.577 | 0.577 | 0.577 | 0.571 | 0.577 | 0.565 | 0.517 | 0.517 | 0.517 |
| CDI–BIC | 0.571 | 0.571 | 0.571 | 0.571 | 0.571 | 0.571 | 0.571 | 0.571 | 0.571 | 0.571 | 0.571 |
| ROGUE | 0.577 | 0.577 | 0.577 | 0.577 | 0.577 | 0.571 | 0.577 | 0.541 | 0.477 | 0.469 | 0.469 |
| SCCAF | 0.571 | 0.571 | 0.571 | 0.571 | 0.571 | 0.571 | 0.571 | 0.571 | 0.571 | 0.571 | 0.571 |
| scClustViz | 0.571 | 0.571 | 0.571 | 0.571 | 0.571 | 0.571 | 0.571 | 0.571 | 0.571 | 0.571 | 0.571 |
| multiK | — | — | — | — | — | — | — | — | — | — | — |
| SUN | 0.571 | 0.571 | 0.571 | 0.571 | 0.571 | 0.571 | 0.571 | 0.571 | 0.571 | 0.571 | 0.571 |
| sc-SHC | 0.000 | 0.000 | 0.000 | 0.000 | 0.000 | 0.000 | 0.000 | 0.000 | 0.000 | 0.000 | 0.000 |
| Best Louvain ARI | 0.577 | 0.577 | 0.577 | 0.577 | 0.577 | 0.571 | 0.577 | 0.577 | 0.577 | 0.577 | 0.577 |
| **GSE98561 · Larval neurons** | | | | | | | | | | | |
| Modularity | 0.900 | 0.900 | 0.900 | 0.900 | 0.900 | 0.934 | 0.900 | 0.902 | 0.902 | 0.902 | 0.902 |
| Silhouette | 0.871 | 0.871 | 0.871 | 0.871 | 0.871 | 0.871 | 0.871 | 0.871 | 0.871 | 0.871 | 0.871 |
| Calinski–Harabasz | 0.919 | 0.920 | 0.920 | 0.920 | 0.920 | 0.871 | 0.920 | 0.920 | 0.920 | 0.920 | 0.920 |
| Davies–Bouldin | 0.919 | 0.919 | 0.919 | 0.919 | 0.919 | 0.919 | 0.919 | 0.919 | 0.919 | 0.919 | 0.000 |
| Dunn | 0.016 | 0.016 | 0.016 | 0.016 | 0.032 | 0.032 | 0.032 | 0.032 | 0.032 | 0.032 | 0.000 |
| CDI–AIC | 0.900 | 0.900 | 0.900 | 0.900 | 0.900 | 0.919 | 0.900 | 0.856 | 0.777 | 0.777 | 0.777 |
| CDI–BIC | 0.016 | 0.016 | 0.016 | 0.016 | 0.101 | 0.101 | 0.101 | 0.101 | 0.101 | 0.101 | 0.101 |
| ROGUE | 0.900 | 0.900 | 0.900 | 0.900 | 0.900 | 0.934 | 0.900 | 0.856 | 0.788 | 0.788 | 0.637 |
| SCCAF | 0.016 | 0.016 | 0.016 | 0.016 | 0.022 | 0.022 | 0.022 | 0.022 | 0.022 | 0.022 | 0.022 |
| scClustViz | 0.016 | 0.016 | 0.541 | 0.512 | 0.484 | 0.484 | 0.484 | 0.484 | 0.484 | 0.484 | 0.484 |
| multiK | — | 0.813 | 0.813 | 0.814 | 0.814 | 0.814 | 0.814 | 0.814 | 0.814 | 0.814 | 0.814 |
| SUN | 0.923 | 0.923 | 0.923 | 0.923 | 0.923 | 0.923 | 0.923 | 0.923 | 0.923 | 0.923 | 0.923 |
| sc-SHC | 0.881 | 0.881 | 0.881 | 0.881 | 0.881 | 0.881 | 0.881 | 0.881 | 0.881 | 0.881 | 0.881 |
| Best Louvain ARI | 0.947 | 0.947 | 0.957 | 0.957 | 0.957 | 0.934 | 0.957 | 0.957 | 0.957 | 0.957 | 0.957 |
| **GSE141807 · Adult fly ventral nerve cord** | | | | | | | | | | | |
| Modularity | 0.365 | 0.365 | 0.365 | 0.359 | 0.359 | 0.303 | 0.359 | 0.384 | 0.384 | 0.384 | 0.384 |
| Silhouette | 0.278 | 0.278 | 0.293 | 0.293 | 0.293 | 0.293 | 0.293 | 0.293 | 0.293 | 0.293 | 0.293 |
| Calinski–Harabasz | 0.278 | 0.178 | 0.174 | 0.174 | 0.113 | 0.113 | 0.113 | 0.113 | 0.113 | 0.113 | 0.113 |
| Davies–Bouldin | 0.129 | 0.059 | 0.059 | 0.011 | 0.001 | 0.001 | 0.001 | 0.001 | 0.001 | 0.001 | 0.000 |
| Dunn | 0.129 | 0.129 | 0.022 | 0.002 | 0.001 | 0.001 | 0.001 | 0.001 | 0.001 | 0.001 | 0.000 |
| CDI–AIC | 0.365 | 0.365 | 0.365 | 0.365 | 0.365 | 0.297 | 0.365 | 0.491 | 0.515 | 0.681 | 0.501 |
| CDI–BIC | 0.341 | 0.332 | 0.319 | 0.319 | 0.319 | 0.297 | 0.319 | 0.491 | 0.492 | 0.492 | 0.492 |
| ROGUE | 0.365 | 0.365 | 0.365 | 0.365 | 0.365 | 0.297 | 0.365 | 0.491 | 0.499 | 0.682 | 0.574 |
| SCCAF | 0.341 | 0.352 | 0.303 | 0.002 | 0.001 | 0.001 | 0.001 | 0.001 | 0.001 | 0.001 | 0.001 |
| scClustViz | 0.341 | 0.059 | 0.022 | 0.002 | 0.005 | 0.005 | 0.005 | 0.005 | 0.005 | 0.005 | 0.005 |
| multiK | 0.306 | 0.306 | 0.306 | 0.312 | 0.317 | — | 0.317 | 0.411 | 0.444 | 0.444 | 0.444 |
| SUN | 0.296 | 0.296 | 0.296 | 0.296 | 0.296 | 0.296 | 0.296 | 0.296 | 0.296 | 0.296 | 0.296 |
| sc-SHC | 0.000 | 0.000 | 0.000 | 0.000 | 0.000 | 0.000 | 0.000 | 0.000 | 0.000 | 0.000 | 0.000 |
| Best Louvain ARI | 0.365 | 0.365 | 0.365 | 0.365 | 0.365 | 0.303 | 0.365 | 0.491 | 0.515 | 0.685 | 0.850 |

For each cohort, the left heatmap compares sampling steps over [0, 1]. The column labeled 0 (MML) includes every partition in that interval. The right heatmap includes every partition up to each indicated ceiling. The final column covers all nonnegative resolutions. Each cell gives the adjusted Rand index (ARI) of the selected partition against the reference labels, rounded to three decimals. Warmer colors indicate higher ranks within a column, based on unrounded ARIs. Equal values share a rank. When a criterion selects several equally scoring partitions, their ARIs receive equal weight. The purple row gives the highest attainable Louvain ARI and is excluded from the ranking. A dash indicates that a criterion selected no partition. NA indicates that a comparison method was inapplicable. SUN and sc-SHC each supply a single partition per cohort wherever applicable. For GSE108313, the five columns on the left contain 6, 11, 18, 56 and 82 distinct partitions, respectively.

### Supplementary Fig. 3. Agreement between rankings from sampled and exhaustive searches

**Supplementary Figure 3 Ranking agreement with complete resolution searches** 1/1

| Dataset | Step for sampling resolution r in [0, 1] | | | | | Upper limit on resolution r | | | | | |
|---|---|---|---|---|---|---|---|---|---|---|---|
| | 0.2 | 0.1 | 0.05 | 0.01 | **0 (MML)** | 0.5 | 1 | 1.5 | 2 | 5 | **+∞ (MML)** |
| Liu · B cells | 0.45 | 0.74 | 1.00 | 1.00 | 1.00 | 0.57 | 0.54 | 0.80 | 0.80 | 0.89 | 1.00 |
| Liu · CD4 T cells | 0.40 | 0.97 | 1.00 | 1.00 | 1.00 | 0.64 | 0.63 | 0.63 | 0.69 | 0.69 | 1.00 |
| Liu · CD8 T cells | 0.96 | 0.94 | 0.94 | 1.00 | 1.00 | 0.38 | 0.81 | 0.83 | 0.83 | 0.83 | 1.00 |
| Liu · T cells | 0.23 | 0.46 | 0.14 | 1.00 | 1.00 | 0.39 | 0.56 | 0.72 | 0.72 | 0.72 | 1.00 |
| Liu · immune cells | −0.19 | 0.21 | 0.16 | 0.68 | 1.00 | 0.63 | 0.66 | 0.69 | 0.79 | 0.82 | 1.00 |
| GSE77944 | 1.00 | 1.00 | 1.00 | 1.00 | 1.00 | 0.65 | 0.73 | 0.79 | 0.83 | 1.00 | 1.00 |
| PRJNA524309 | 0.59 | 1.00 | 1.00 | 1.00 | 1.00 | 0.39 | 0.45 | 0.45 | 0.50 | 0.63 | 1.00 |
| GSE117055 | 0.53 | 0.53 | 0.53 | 1.00 | 1.00 | 0.55 | 0.64 | 0.64 | 0.64 | 0.64 | 1.00 |
| GSE75478 | 0.71 | 0.80 | 1.00 | 1.00 | 1.00 | 0.31 | 0.39 | 0.48 | 0.51 | 0.51 | 1.00 |
| GSE81904 | 0.51 | 0.54 | 0.71 | 0.88 | 1.00 | −0.01 | 0.28 | 0.47 | 0.47 | 0.47 | 1.00 |
| GSE108313 | 0.53 | 0.61 | 0.57 | 0.58 | 1.00 | 0.16 | 0.31 | 0.42 | 0.45 | 0.50 | 1.00 |
| GSE92522 | 0.99 | 0.99 | 0.99 | 1.00 | 1.00 | 0.61 | 0.87 | 0.88 | 0.93 | 0.93 | 1.00 |
| GSE94820 | 0.43 | 1.00 | 1.00 | 1.00 | 1.00 | 0.54 | 0.94 | 0.94 | 1.00 | 1.00 | 1.00 |
| GSE106540 | 1.00 | 1.00 | 1.00 | 1.00 | 1.00 | 0.46 | −0.25 | 0.35 | 0.81 | 0.81 | 1.00 |
| GSE98561 | 0.94 | 0.96 | 0.98 | 0.98 | 1.00 | 0.42 | 0.55 | 0.68 | 0.71 | 0.71 | 1.00 |
| GSE141807 | 0.72 | 0.77 | 0.82 | 0.95 | 1.00 | 0.79 | 0.87 | 0.91 | 0.90 | 0.93 | 1.00 |

**Kendall’s τ-b** −1 +1 — Undefined

Kendall’s $\tau$-b measures agreement between the rankings of clustering criteria and methods and accounts for ties. Sampling steps are compared with exhaustive enumeration over [0, 1]. Finite ceilings are compared with exhaustive enumeration over all nonnegative resolutions. Each comparison uses methods with an available ARI in both rankings. A value of $+1$ indicates identical ranks, $-1$ reversed ranks and 0 no rank association.

### Supplementary Fig. 4. Sampling affects criterion rankings in Leiden

**The resolution step and upper limit can change method rankings in the Leiden model evaluated by MML**

With a step of 0.01, all four datasets yielded the same partitions as complete enumeration on [0, 1].

Seurat Leiden (RBConfiguration)

**ARI values** **Rank** 1 13 **Best Leiden ARI (unranked)** 0 1 **Missing values** — No selection NA Not applicable

| **Clustering criterion or method** | **a** **Step for sampling resolution r in [0, 1]** | | | | | **b** **Upper limit on resolution r (complete enumeration)** | | | | | |
|---|---|---|---|---|---|---|---|---|---|---|---|
| | 0.2 | 0.1 | 0.05 | 0.01 | **0 (MML)** | 0.5 | 1 | 1.5 | 2 | 5 | **+∞ (MML)** |
| **Tintori · Two-cell embryos** | | | | | | | | | | | 10 cells |
| **Candidate partitions** | **2** | **3** | **3** | **3** | **3** | **1** | **3** | **7** | **10** | **10** | **10** |
| Modularity | 1.000 | 1.000 | 1.000 | 1.000 | 1.000 | 0.000 | 1.000 | 1.000 | 1.000 | 1.000 | 1.000 |
| Silhouette | 1.000 | 1.000 | 1.000 | 1.000 | 1.000 | — | 1.000 | 1.000 | 1.000 | 1.000 | 1.000 |
| Calinski–Harabasz | 1.000 | 1.000 | 1.000 | 1.000 | 1.000 | — | 1.000 | 0.625 | 0.625 | 0.625 | 0.625 |
| Davies–Bouldin | 1.000 | 0.597 | 0.597 | 0.597 | 0.597 | — | 0.597 | 0.374 | 0.110 | 0.110 | 0.110 |
| Dunn | 1.000 | 0.597 | 0.597 | 0.597 | 0.597 | — | 0.597 | 0.597 | 0.597 | 0.597 | 0.597 |
| CDI–AIC | 0.000 | 0.000 | 0.000 | 0.000 | 0.000 | 0.000 | 0.000 | 0.000 | 0.000 | 0.000 | 0.000 |
| CDI–BIC | 0.000 | 0.000 | 0.000 | 0.000 | 0.000 | 0.000 | 0.000 | 0.000 | 0.217 | 0.217 | 0.217 |
| ROGUE | 0.000 | 0.000 | 0.000 | 0.000 | 0.000 | 0.000 | 0.000 | 0.000 | 0.000 | 0.000 | 0.000 |
| SCCAF | 1.000 | 1.000 | 1.000 | 1.000 | 1.000 | — | 1.000 | 1.000 | 1.000 | 1.000 | 1.000 |
| scClustViz | 1.000 | 0.799 | 0.799 | 0.799 | 0.799 | — | 0.799 | 0.648 | 0.468 | 0.468 | 0.468 |
| multiK | — | — | — | — | — | — | — | — | — | — | — |
| SUN (fixed) | 1.000 | 1.000 | 1.000 | 1.000 | 1.000 | 1.000 | 1.000 | 1.000 | 1.000 | 1.000 | 1.000 |
| sc-SHC (fixed) | 0.000 | 0.000 | 0.000 | 0.000 | 0.000 | 0.000 | 0.000 | 0.000 | 0.000 | 0.000 | 0.000 |
| **Best Leiden ARI** | 1.000 | 1.000 | 1.000 | 1.000 | 1.000 | 0.000 | 1.000 | 1.000 | 1.000 | 1.000 | 1.000 |
| **Northcutt · Crab neurons** | | | | | | | | | | | 38 cells |
| **Candidate partitions** | **5** | **5** | **6** | **7** | **7** | **5** | **7** | **8** | **8** | **32** | **49** |
| Modularity | 0.738 | 0.738 | 0.738 | 0.738 | 0.738 | 0.859 | 0.738 | 0.738 | 0.738 | 0.738 | 0.738 |
| Silhouette | 0.859 | 0.859 | 0.492 | 0.376 | 0.376 | 0.376 | 0.376 | 0.376 | 0.376 | 0.376 | 0.376 |
| Calinski–Harabasz | 0.859 | 0.859 | 0.859 | 0.859 | 0.859 | 0.859 | 0.859 | 0.775 | 0.775 | 0.775 | 0.009 |
| Davies–Bouldin | 0.738 | 0.738 | 0.738 | 0.738 | 0.738 | 0.859 | 0.738 | 0.775 | 0.775 | 0.260 | 0.009 |
| Dunn | 0.800 | 0.800 | 0.492 | 0.492 | 0.492 | 0.492 | 0.492 | 0.492 | 0.492 | 0.260 | 0.009 |
| CDI–AIC | 0.000 | 0.000 | 0.000 | 0.000 | 0.000 | 0.000 | 0.000 | 0.000 | 0.000 | 0.000 | 0.000 |
| CDI–BIC | 0.000 | 0.000 | 0.000 | 0.000 | 0.000 | 0.000 | 0.000 | 0.000 | 0.000 | 0.000 | 0.000 |
| ROGUE | 0.741 | 0.741 | 0.741 | 0.741 | 0.741 | 0.741 | 0.741 | 0.741 | 0.741 | 0.741 | 0.741 |
| SCCAF | 0.739 | 0.739 | 0.492 | 0.376 | 0.376 | 0.376 | 0.376 | 0.376 | 0.376 | 0.376 | 0.376 |
| scClustViz | 0.780 | 0.780 | 0.723 | 0.665 | 0.665 | 0.617 | 0.665 | 0.681 | 0.681 | 0.505 | 0.371 |
| multiK | — | — | — | — | — | — | — | — | — | — | — |
| SUN (fixed) | 0.930 | 0.930 | 0.930 | 0.930 | 0.930 | 0.930 | 0.930 | 0.930 | 0.930 | 0.930 | 0.930 |
| sc-SHC (fixed) | 0.000 | 0.000 | 0.000 | 0.000 | 0.000 | 0.000 | 0.000 | 0.000 | 0.000 | 0.000 | 0.000 |
| **Best Leiden ARI** | 0.859 | 0.859 | 0.859 | 0.859 | 0.859 | 0.859 | 0.859 | 0.859 | 0.859 | 0.859 | 0.859 |
| **Villani · CD1C+ dendritic cells** | | | | | | | | | | | 64 cells |
| **Candidate partitions** | **3** | **3** | **3** | **3** | **3** | **3** | **3** | **4** | **6** | **92** | **106** |
| Modularity | 0.427 | 0.427 | 0.427 | 0.427 | 0.427 | 0.427 | 0.427 | 0.427 | 0.427 | 0.427 | 0.427 |
| Silhouette | 0.817 | 0.817 | 0.817 | 0.817 | 0.817 | 0.817 | 0.817 | 0.817 | 0.817 | 0.817 | 0.817 |
| Calinski–Harabasz | 0.817 | 0.817 | 0.817 | 0.817 | 0.817 | 0.817 | 0.817 | 0.817 | 0.817 | 0.817 | 0.817 |
| Davies–Bouldin | 0.817 | 0.817 | 0.817 | 0.817 | 0.817 | 0.817 | 0.817 | 0.374 | 0.340 | 0.025 | 0.001 |
| Dunn | 0.817 | 0.817 | 0.817 | 0.817 | 0.817 | 0.817 | 0.817 | 0.817 | 0.817 | 0.817 | 0.817 |
| CDI–AIC | NA | NA | NA | NA | NA | NA | NA | NA | NA | NA | NA |
| CDI–BIC | NA | NA | NA | NA | NA | NA | NA | NA | NA | NA | NA |
| ROGUE | NA | NA | NA | NA | NA | NA | NA | NA | NA | NA | NA |
| SCCAF | 0.817 | 0.817 | 0.817 | 0.817 | 0.817 | 0.817 | 0.817 | 0.817 | 0.817 | 0.817 | 0.817 |
| scClustViz | 0.817 | 0.817 | 0.817 | 0.817 | 0.817 | 0.817 | 0.817 | 0.817 | 0.817 | 0.817 | 0.817 |
| multiK | NA | NA | NA | NA | NA | NA | NA | NA | NA | NA | NA |
| SUN (fixed) | 0.394 | 0.394 | 0.394 | 0.394 | 0.394 | 0.394 | 0.394 | 0.394 | 0.394 | 0.394 | 0.394 |
| sc-SHC (fixed) | NA | NA | NA | NA | NA | NA | NA | NA | NA | NA | NA |
| **Best Leiden ARI** | 0.817 | 0.817 | 0.817 | 0.817 | 0.817 | 0.817 | 0.817 | 0.817 | 0.817 | 0.817 | 0.817 |
| **Patil · Memory CD4 T cells** | | | | | | | | | | | 143 cells |
| **Candidate partitions** | **1** | **1** | **1** | **1** | **1** | **1** | **1** | **41** | **117** | **289** | **296** |
| Modularity | 0.571 | 0.571 | 0.571 | 0.571 | 0.571 | 0.571 | 0.571 | 0.571 | 0.571 | 0.571 | 0.571 |
| Silhouette | 0.571 | 0.571 | 0.571 | 0.571 | 0.571 | 0.571 | 0.571 | 0.571 | 0.571 | 0.571 | 0.571 |
| Calinski–Harabasz | 0.571 | 0.571 | 0.571 | 0.571 | 0.571 | 0.571 | 0.571 | 0.571 | 0.571 | 0.571 | 0.571 |
| Davies–Bouldin | 0.571 | 0.571 | 0.571 | 0.571 | 0.571 | 0.571 | 0.571 | 0.500 | 0.448 | 0.011 | 0.000 |
| Dunn | 0.571 | 0.571 | 0.571 | 0.571 | 0.571 | 0.571 | 0.571 | 0.571 | 0.571 | 0.571 | 0.571 |
| CDI–AIC | 0.571 | 0.571 | 0.571 | 0.571 | 0.571 | 0.571 | 0.571 | 0.538 | 0.538 | 0.538 | 0.538 |
| CDI–BIC | 0.571 | 0.571 | 0.571 | 0.571 | 0.571 | 0.571 | 0.571 | 0.571 | 0.571 | 0.571 | 0.571 |
| ROGUE | 0.571 | 0.571 | 0.571 | 0.571 | 0.571 | 0.571 | 0.571 | 0.538 | 0.538 | 0.538 | 0.538 |
| SCCAF | 0.571 | 0.571 | 0.571 | 0.571 | 0.571 | 0.571 | 0.571 | 0.571 | 0.571 | 0.571 | 0.571 |
| scClustViz | 0.571 | 0.571 | 0.571 | 0.571 | 0.571 | 0.571 | 0.571 | 0.571 | 0.571 | 0.571 | 0.571 |
| multiK | — | — | — | — | — | — | — | — | — | — | — |
| SUN (fixed) | 0.571 | 0.571 | 0.571 | 0.571 | 0.571 | 0.571 | 0.571 | 0.571 | 0.571 | 0.571 | 0.571 |
| sc-SHC (fixed) | 0.000 | 0.000 | 0.000 | 0.000 | 0.000 | 0.000 | 0.000 | 0.000 | 0.000 | 0.000 | 0.000 |
| **Best Leiden ARI** | 0.571 | 0.571 | 0.571 | 0.571 | 0.571 | 0.571 | 0.571 | 0.571 | 0.571 | 0.571 | 0.571 |

The top row gives the number of distinct partitions. Other rows show adjusted Rand indices (ARIs) for the four datasets in Fig. 3 with at most 150 cells. Warmer colors indicate higher ranks based on unrounded ARIs. Equal values share a rank. Purple marks the highest attainable ARI, excluded from ranking. A dash indicates no eligible partition and NA an inapplicable method.

**a,** Grid steps in [0, 1] compared with complete enumeration (0). A step of 0.2 changed the rankings for Tintori and Northcutt.

**b,** Complete enumeration up to each upper limit. A limit of 1 changed all four rankings relative to the unrestricted search ($+\infty$). Leiden retained existing self-loops (Supplementary Note 2.4).

### Supplementary Fig. 5. Extending the resolution range leaves both selected partitions unchanged

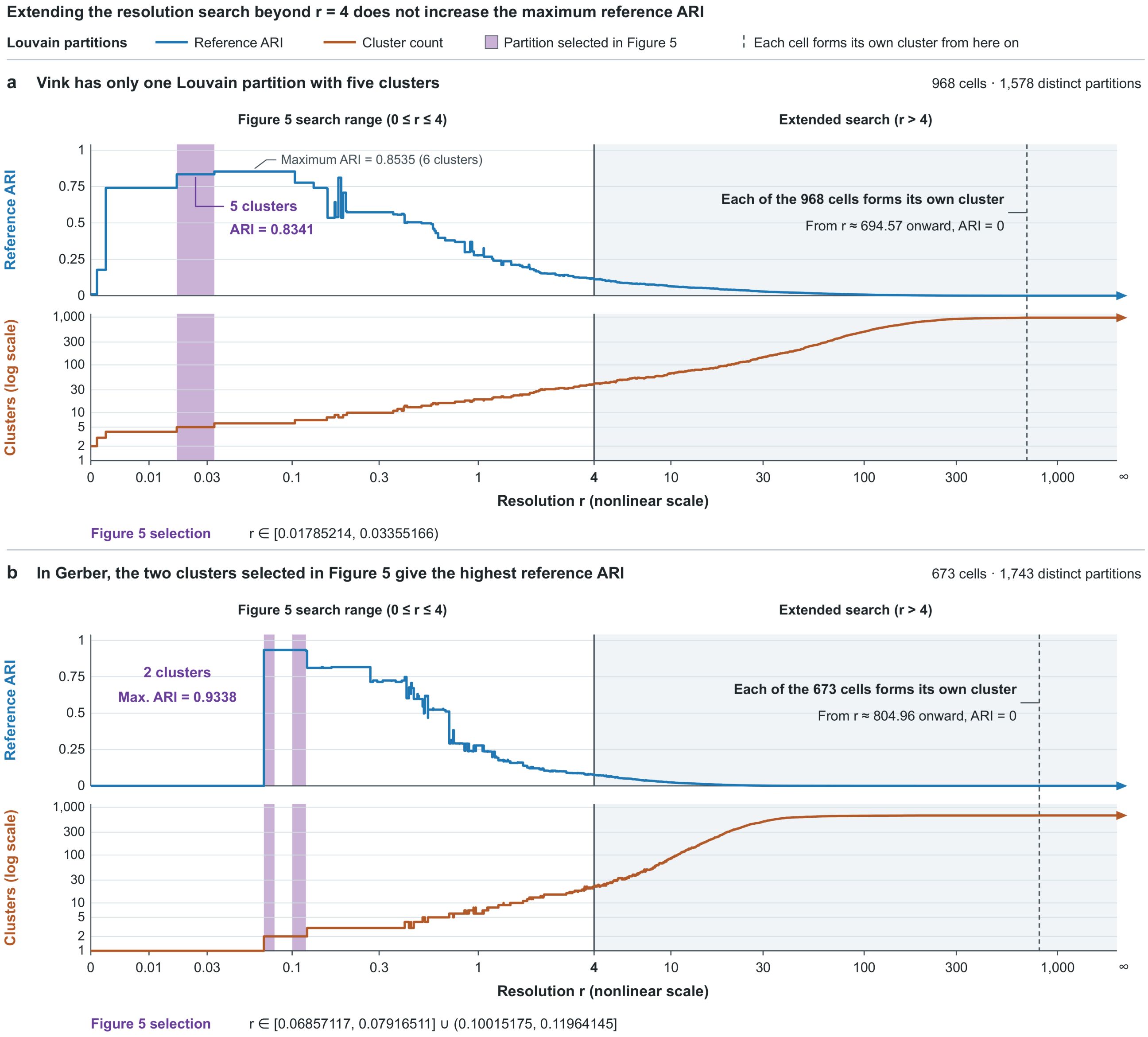



Both analyses use the reconstructed graphs and Louvain rules in Fig. 5. Blue shows the adjusted Rand index (ARI) against published groups and brown shows the cluster count on a logarithmic scale. Horizontal tick labels give resolution $r$, spaced according to $\log_{10}(1 + 100r)$ to show low resolutions in detail. Gray marks $r > 4$. Purple bands mark all intervals yielding the partition selected in Fig. 5. From the dashed vertical line onward, each cell remains in its own cluster and ARI stays at zero. Arrows indicate that this partition persists at all higher resolutions.

**a,** Only one of the 1,578 partitions in Vink had five clusters. It uniquely maximized CH among 1,577 eligible partitions (ARI 0.8341). The highest attainable ARI was 0.8535, with six clusters.

**b,** Three of the 1,743 partitions in Gerber had two clusters. One occurred in two separate intervals, uniquely minimized weighted Ncut among 1,741 eligible partitions and attained the highest ARI (0.9338).

### Supplementary Fig. 6. MML enumerates partitions under Seurat’s Louvain rules

**MML enumerates partitions under Seurat’s Louvain rules**

Exact arithmetic · 10 starts · Seed 0

**a** **Internal scores select a partition without using the published cell labels**

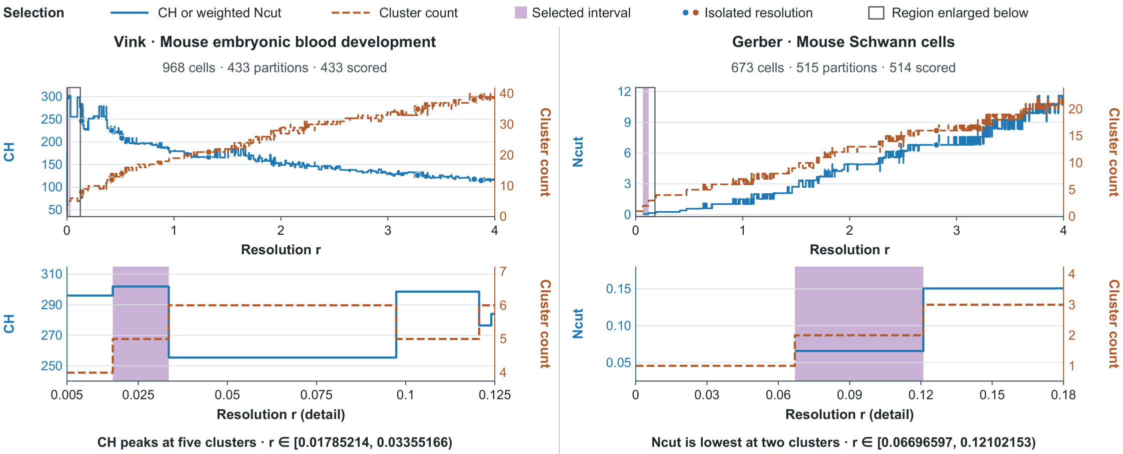



**b** **In Vink, CH and ARI peak at different five-cluster partitions**

Rows show published cell types, columns show Louvain clusters and numbers give cell counts.

**Share of cluster** 0 100%

**A Vink · Maximum CH**

**CH = 301.94 · ARI = 0.8341**

$r \in [0.01785214, 0.03355166)$

| | A1 | A2 | A3 | A4 | A5 |
|---|---|---|---|---|---|
| HC1 | 404 | 1 | 0 | 0 | 0 |
| EC | 3 | 332 | 0 | 0 | 0 |
| HC2 | 59 | 0 | 65 | 0 | 0 |
| UC1 | 0 | 0 | 0 | 85 | 0 |
| UC2 | 1 | 11 | 0 | 2 | 5 |

**891 of 968 cells match after alignment**

**B Vink · Highest ARI**

**CH = 298.58 · ARI = 0.9434**

$r \in [0.09736659, 0.12061678)$

| | B1 | B2 | B3 | B4 | B5 |
|---|---|---|---|---|---|
| HC1 | 403 | 1 | 1 | 0 | 0 |
| EC | 1 | 332 | 2 | 0 | 0 |
| HC2 | 9 | 0 | 115 | 0 | 0 |
| UC1 | 0 | 0 | 0 | 85 | 0 |
| UC2 | 0 | 11 | 1 | 2 | 5 |

**940 of 968 cells match after alignment**

**C Gerber · Lowest Ncut and highest ARI**

**Ncut = 0.065710 · ARI = 0.9697**

$r \in [0.06696597, 0.12102153)$

| | C1 | C2 |
|---|---|---|
| nm(R)SC | 470 | 0 |
| mSC | 5 | 198 |

**668 of 673 cells match after alignment**

**c** **All five grids find the minimum Ncut, but the coarsest grid misses the maximum CH**

**Resolution search over [0, 4]**

**Exact match to the partition selected by MML and the same criterion** 🟦 Yes 🟧 No

**Vink · Maximize CH**

| Step | Candidates | Choice | CH | ARI | Match |
|---|---|---|---|---|---|
| 0.1 | 41 | B (5 clusters) | 298.58 | 0.9434 | 🟧 |
| 0.01 | 244 | A (5 clusters) | 301.94 | 0.8341 | 🟦 |
| 0.005 | 308 | A (5 clusters) | 301.94 | 0.8341 | 🟦 |
| 0.001 | 398 | A (5 clusters) | 301.94 | 0.8341 | 🟦 |
| 0.0005 | 407 | A (5 clusters) | 301.94 | 0.8341 | 🟦 |
| **MML** | **433** | **A (5 clusters)** | **301.94** | **0.8341** | 🟦 |

**Gerber · Minimize weighted Ncut**

| Step | Candidates | Choice | Ncut | ARI | Match |
|---|---|---|---|---|---|
| 0.1 | 37 | C (2 clusters) | 0.065710 | 0.9697 | 🟦 |
| 0.01 | 227 | C (2 clusters) | 0.065710 | 0.9697 | 🟦 |
| 0.005 | 329 | C (2 clusters) | 0.065710 | 0.9697 | 🟦 |
| 0.001 | 459 | C (2 clusters) | 0.065710 | 0.9697 | 🟦 |
| 0.0005 | 484 | C (2 clusters) | 0.065710 | 0.9697 | 🟦 |
| **MML** | **515** | **C (2 clusters)** | **0.065710** | **0.9697** | 🟦 |

MML enumerated Seurat Louvain partitions on the graphs in Fig. 5 for $r \in [0, 4]$. We used the same criteria as in Fig. 5 (Supplementary Note 2.4).

**a,** Blue lines show the internal score (left axis) and dashed brown lines the cluster count (right axis). Dots mark isolated resolutions. Lower panels enlarge the boxed regions. Purple bands show where the selected partition occurs. We maximized CH in Vink and minimized weighted Ncut in Gerber without specifying a target cluster count.

**b,** Rows show published cell types and columns show clusters. Numbers give cell counts and red intensity gives column percentages. We paired types and clusters to maximize agreement. Of 124 HC2 cells in Vink, 65 matched HC2 in the CH optimum (A, ARI 0.8341) and 115 in the partition with the highest ARI (B, 0.9434). In Gerber, C had both the lowest Ncut and the highest ARI (0.9697).

**c,** Candidate counts precede scoring. Blue squares denote identical membership under grid search and MML, orange squares a difference. In Vink, the 0.1 grid selected B and the four finer grids selected A. All five grids selected C in Gerber.

### Supplementary Fig. 7. MML enumerates Louvain partitions for handwritten digits and human activity data

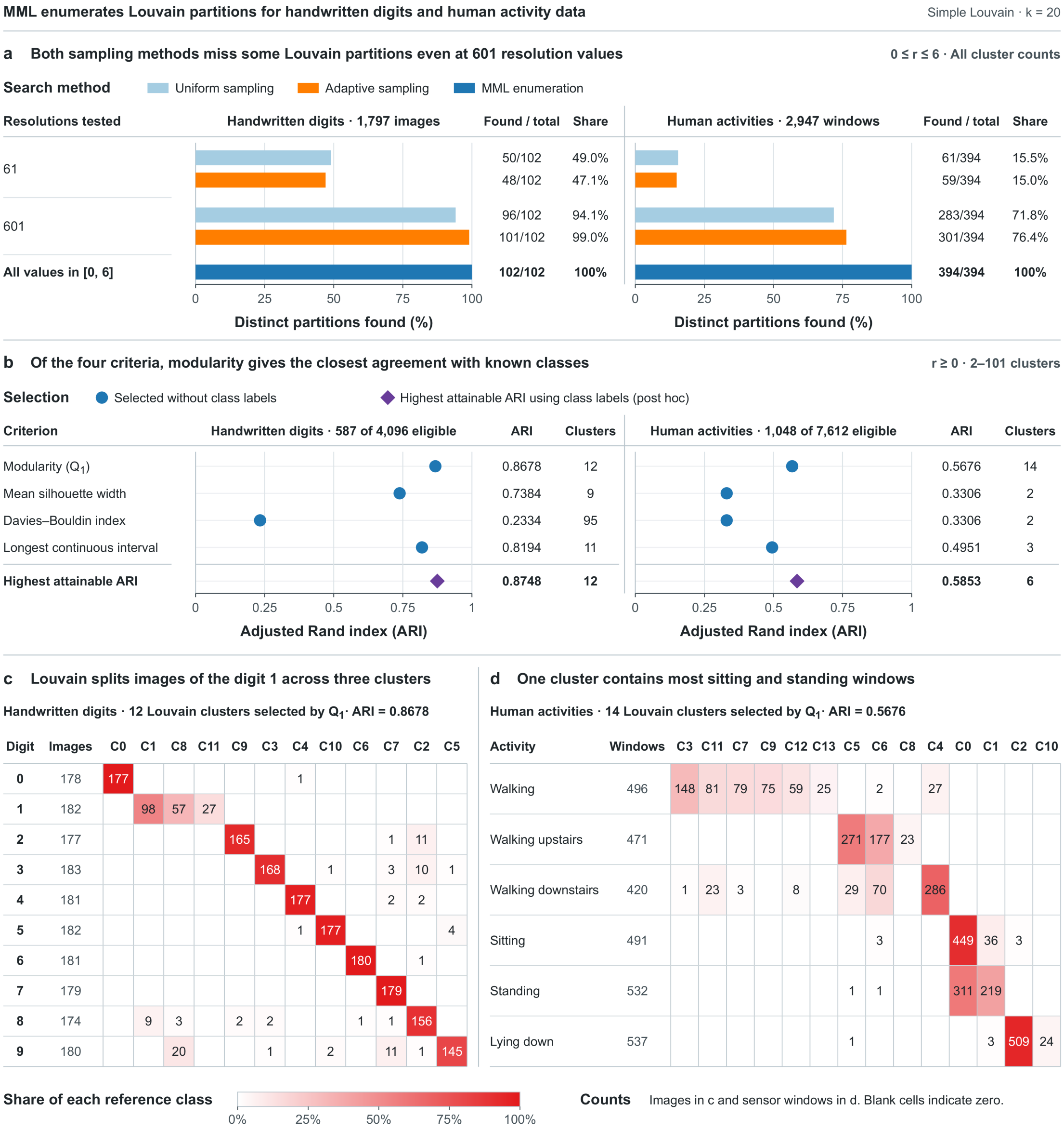



| Resolutions tested | Handwritten digits · 1,797 images: Found / total | Share | Human activities · 2,947 windows: Found / total | Share |
|---|---|---|---|---|
| 61 | 50/102 | 49.0% | 61/394 | 15.5% |
| | 48/102 | 47.1% | 59/394 | 15.0% |
| 601 | 96/102 | 94.1% | 283/394 | 71.8% |
| | 101/102 | 99.0% | 301/394 | 76.4% |
| **All values in [0, 6]** | **102/102** | **100%** | **394/394** | **100%** |



| Criterion | Handwritten digits · 587 of 4,096 eligible: ARI | Clusters | Human activities · 1,048 of 7,612 eligible: ARI | Clusters |
|---|---|---|---|---|
| Modularity ($Q_1$) | 0.8678 | 12 | 0.5676 | 14 |
| Mean silhouette width | 0.7384 | 9 | 0.3306 | 2 |
| Davies–Bouldin index | 0.2334 | 95 | 0.3306 | 2 |
| Longest continuous interval | 0.8194 | 11 | 0.4951 | 3 |
| **Highest attainable ARI** | **0.8748** | **12** | **0.5853** | **6** |



| Digit | Images | C0 | C1 | C8 | C11 | C9 | C3 | C4 | C10 | C6 | C7 | C2 | C5 |
|---|---|---|---|---|---|---|---|---|---|---|---|---|---|
| **0** | 178 | 177 | | | | | | 1 | | | | | |
| **1** | 182 | | 98 | 57 | 27 | | | | | | | | |
| **2** | 177 | | | | | 165 | | | | | 1 | 11 | |
| **3** | 183 | | | | | | 168 | | 1 | | 3 | 10 | 1 |
| **4** | 181 | | | | | | | 177 | | | 2 | 2 | |
| **5** | 182 | | | | | | | 1 | 177 | | | | 4 |
| **6** | 181 | | | | | | | | | 180 | | 1 | |
| **7** | 179 | | | | | | | | | | 179 | | |
| **8** | 174 | | 9 | 3 | | 2 | 2 | | | 1 | 1 | 156 | |
| **9** | 180 | | | 20 | | | 1 | | 2 | | 11 | 1 | 145 |



| Activity | Windows | C3 | C11 | C7 | C9 | C12 | C13 | C5 | C6 | C8 | C4 | C0 | C1 | C2 | C10 |
|---|---|---|---|---|---|---|---|---|---|---|---|---|---|---|---|
| Walking | 496 | 148 | 81 | 79 | 75 | 59 | 25 | | 2 | | 27 | | | | |
| Walking upstairs | 471 | | | | | | | 271 | 177 | 23 | | | | | |
| Walking downstairs | 420 | 1 | 23 | 3 | | 8 | | 29 | 70 | | 286 | | | | |
| Sitting | 491 | | | | | | | | 3 | | | 449 | 36 | 3 | |
| Standing | 532 | | | | | | | 1 | 1 | | | 311 | 219 | | |
| Lying down | 537 | | | | | | | 1 | | | | | 3 | 509 | 24 |



We analyzed 1,797 digit images and 2,947 smartphone sensor windows from nine participants (Supplementary Note 2.4).

**a,** Bars show the percentage of distinct partitions recovered over [0, 6] without a cluster limit. Uniform (light blue) and adaptive (orange) sampling used 61 or 601 resolutions. MML (dark blue) enumerated all partitions. Both 601-point searches found the optima for the first three criteria in **b** and the maximum adjusted Rand index (ARI) within [0, 6].

**b,** Across all nonnegative resolutions, we scored partitions with 2–101 clusters. Blue circles show ARI after selection without class labels. Purple diamonds give the highest attainable ARI using the ten digit or six activity labels. We measured continuous interval widths on the complete path.

**c,d,** For partitions selected by classical modularity ($Q_1$), rows represent known classes and columns represent clusters. Red intensity gives row percentages. Numbers show nonzero counts. For every digit except 1, at least 80% of its images clustered together (**c**). Cluster C2 contained 509 of 537 windows labeled as lying down. C0 included 449 labeled as sitting and 311 as standing (**d**).

### Supplementary Note 1. Completeness and complexity of MML

**1.1. Statement.** Fix a graph on $n \geq 1$ cells formed from lists of $k > 0$ neighbors, a symmetric pruning mask, positive total weight and the Simple Louvain rules in Methods. Let $P(r)$ be its final partition at real resolution $r$. For fixed $k$, an algorithm returns the distinct partitions and their resolution sets, with the following equivalence for its output set $A$.

$$P \in A \quad \Longleftrightarrow \quad \exists\, r \geq 0,\ P = P(r).$$

The dense reference algorithm uses at most $C(k)n^{14}$ exact arithmetic and table operations, including deduplication and scoring by classical modularity. We first prove a fact shared by all three clustering models, then establish the model-specific bounds. The argument uses the dependence of greedy decisions on one real parameter.[21]

**Coverage lemma.** Consider a terminating deterministic algorithm. Its state includes the labels, current position, stored variables and, if used, the random generator state. Each decision passes only its winning option to the next step. A binary comparison is a decision between two options. Only comparisons among affine scores $a - rb$ read $r$. Suppose the set of their possible isolated intersections is finite over all reachable states and ties have a fixed priority at each state. Include 0 among the boundaries. On each open interval between consecutive boundaries every comparison has constant order. Identical lines remain tied and parallel distinct lines never cross. Two runs on the same interval start in the same state. If their states agree before a step, the available actions, comparison outcomes and next states agree. Induction gives identical final states. This also covers the open ray after the last boundary. Evaluating each boundary separately therefore yields every output, including any appearing only at one point. Each recorded output has a witness, either the boundary itself or any interior point of its interval.

**Finding only relevant boundaries.** At $x$, run the ordinary algorithm for the point. For the open interval to its right, maximize $a - xb$, then minimize $b$ among ties, then use the fixed priority. This is exactly the choice immediately to the right. For a winner $w$, only a challenger $j$ with $b_j < b_w$ can overtake it. Its crossing is

$$y_j = (a_w - a_j)/(b_w - b_j) > x.$$

Take the earliest such crossing over all decisions in the right-hand run. Until then, induction preserves that run. If there is no crossing, it covers the remaining ray. Otherwise continue from that point. Each step advances to a strictly larger boundary from the finite set. This proves termination of the scan and both directions of the claim whenever the individual runs terminate.

#### 1.2. A polynomial set of possible boundaries for Simple Louvain

**Clearing denominators.** Let $D = (2k)!$. As the shared count $s$ ranges from 0 to $k$, every denominator $2k - s$ divides $D$. Multiply all weights by $D$ and use $w, d, T, X, Y$ for the scaled quantities. This leaves $Q_r$ unchanged. With $m$ positive undirected edges, $0 < T \leq 2Dm \leq Dn^2$. In these units the objective has two integer coefficients,

$$F_r(P) = T^2 Q_r(P) = TX(P) - rY(P).$$

The internal weight lies between 0 and $T$. Community volumes are nonnegative integers summing to $T$, so their squared sum is at most $T^2$. There are at most $H = (T + 1)(T^2 + 1)$ possible pairs $(X, Y)$, even though many more partitions may exist.

**Local comparisons.** For two possible destinations $C$ and $B$ of a unit $U$, subtract the two resulting scores. Internal weights of $U$ cancel. Expanding the squared volumes gives

$$F_r(P_C) - F_r(P_B) = 2T[w(U, C) - w(U, B)] - 2rd_U(d_C - d_B).$$

This is twice the difference of the local scores in Methods. At contraction, each unit stores the sum of the original degrees of its members. Its links to other units are sums of original weights. Edges inside the unit stay internal for every later assignment. Therefore the same identity holds at every level, including a comparison with staying.

**Counting intersections.** A nonconstant comparison can vanish only at $r = Tp/q$, where $p$ is a difference of internal weights and $q \neq 0$ a difference of squared-volume sums. As $-T \leq p \leq T$ and $-T^2 \leq q \leq T^2$, the number of distinct boundaries including zero is at most

$$J = (2T + 1)(2T^2 + 1) + 1 = O_k(n^6).$$

This counts possible differences directly. The estimate includes comparisons that no execution ever reaches.

**Termination.** At fixed $r$, any accepted move strictly increases $F_r$. Contraction preserves the partition of the original cells and its score. Hence there are at most $H$ improving moves across all levels together. Each level ends with one unchanged pass. Each further contraction reduces the number of units, so there are at most $n$ levels. The right-hand execution has the same bound because all comparisons agree with those at a real number between consecutive possible boundaries. The coverage lemma now applies.

**Exact example in Fig. 1.** Visit vertices 1 through 24 in order. Form cliques on 4, 5, 15, 18 and on 12, 16, 21, 24. Add edges (5,20), (7,21) and (4,24). Connect all pairs among the other 16 vertices except the following 40 pairs.

(1,3), (1,7), (1,10), (1,11), (1,13), (1,20), (1,22), (2,8), (2,9), (2,19), (2,20), (3,7), (3,9), (3,10), (3,22), (6,10), (7,10), (7,13), (7,14), (7,19), (7,22), (7,23), (8,9), (8,14), (8,22), (9,13), (9,17), (9,23), (10,20), (11,13), (11,14), (11,17), (11,19), (13,19), (13,20), (13,22), (14,22), (17,19), (17,23), (20,23).

#### 1.3. Operation count and optimization over the returned partitions

**A dense reference algorithm.** We count an exact scalar operation, comparison or indexed table access at unit cost. Constructing the tables is charged separately. From the neighbor sets and pruning mask, a direct implementation constructs the integer graph in $O_k(n^3)$ operations and computes the degrees in $O(n^2)$. This count begins after constructing the neighbor lists.

For each level, tabulate the weight from every unit to each original cell by summing the incident weights of its members. This takes at most $O(n^3)$ operations per level. At a visit, one scan over the original cells groups these entries by the current community, excluding the moving unit. The same pass accumulates volumes. Comparing the at most $n + 1$ options, tracking the next crossing and updating membership cost $O(n)$ operations in total.

There are at most $H$ passes with a move and at most $n$ passes without one. A run therefore visits at most $n(H + n + 1)$ units. Table construction over all levels costs $O(n^4)$. Allowing $O(n)$ per pass to check changes and relabeling at each level, the cost per point or right-hand run is

$$O(n^4 + n^2(H + n + 1)) = O_k(n^8).$$

The scan needs at most two runs for each of $J$ boundaries. This costs $O_k(n^{14})$. For each returned partition we label a cluster by its smallest original cell index. Comparing at most $2J$ such vectors pairwise costs $O(nJ^2)$, and computing $Q_1$ for each distinct vector costs $O(n^2J)$. Both fit within $O_k(n^{13})$. Recording the interval and its endpoint flags with each vector and collecting all tied maxima do not increase the overall bound. This proves the stated theorem.

**Precision.** For fixed $k$, all numerators and denominators of the boundaries in section 1.2 have polynomial magnitude. We can store the original integer coefficients and compare fractions by cross multiplication. Each such comparison uses integers of $O_k(\log(n+2))$ bits. This also gives polynomial bit complexity for this construction, without assigning the same exponent to bit operations.

**Sharing computations.** The implementation in Fig. 2 splits the current interval according to the upper envelope of the available lines. Assigning each crossing by the point rule makes the child sets disjoint and exhaustive. Induction on the number of visits shows that a child inherits exactly the state of a fresh run at every resolution it contains. Even if adjacent branches later agree, distinct histories cannot create an extra output.

**Other criteria.** There are polynomially many distinct partitions and interval records. A polynomial-time test of eligibility, score computation and comparison for each candidate therefore gives a polynomial-time method for retaining all maximizers or minimizers. Additional data, such as expression measurements, count toward the input size. The bound on enumeration alone places no fixed exponent on this additional computation.

#### 1.4. Seurat Louvain with repeated starts and refinement

**Proposition.** The same coverage result holds for the exact-arithmetic versions of Seurat Louvain algorithms 1 and 2, including selection across starts and fixed singleton processing. Fix the seed, permutation and tie rules, the number $S \geq 1$ of starts and the limit $I \geq 1$ on outer iterations per start. At each resolution reset the generator once. Successive starts share its stream. Each start begins with singleton cells. Candidates are neighboring groups and one empty group. The empty group wins at zero. Positive ties favor the smallest current identifier. A local phase visits a cyclic permutation of units. If the coarser level changed the partition, algorithm 2 performs another local phase after projecting the solution onto finer units. We stop a start when an iteration makes no change or reaches the limit. The earlier start wins a score tie.

**Objectives.** Retain the integer weights of section 1.2. Give each cell a mass and let $M$ be the total mass. Write $Y$ for the sum of squared community masses. Both objectives have the form $F_r = AX - rBY$. For the weighted-degree objective, mass is degree and $(M, A, B) = (T, T, 1)$. For unit mass, $(M, A, B) = (n, 1, D)$. The factor $D$ restores the units of the original weights. These objectives are separate choices from the algorithm number. We use $r \geq 0$ for the former and the Seurat domain $0 \leq r \leq 1$ for the latter.

For a unit of mass $u$, the score for joining a remaining group of mass $v$ is $Aw(U, C) - rBuv$. The empty-group score is zero. This follows by subtraction as in section 1.2. Masses add on contraction. Projecting the coarse solution back onto the initial cells preserves the objective. Thus at most $L = (T+1)(M^2+1)$ coefficient pairs occur. All isolated nonnegative intersections, including comparisons between completed starts, have the form

$$r = Ap/(Bq), \qquad 0 \leq p \leq T, \quad 1 \leq q \leq M^2$$

for integers $p, q$. These give at most $L$ boundaries before any imposed endpoint. The coverage lemma includes the generator state, so two runs need not consume the same number of draws at different resolutions. Runs within a single open interval consume the same draws because their preceding decisions agree. The following argument proves termination even when a move leaves the objective unchanged.

#### 1.5. Bounding Seurat moves that leave the score unchanged

**A decreasing quantity for ties.** Temporarily remove one unit. If returning to its group has positive score, that group contains a neighbor and is considered. Otherwise the empty option is at least as good. Thus a move never decreases the objective. In one local phase let $c$ be the current number of nonempty groups and $g_i$ the group identifier of unit $i$. Identifiers range from 0 to $n-1$ and are compacted only after the phase. Count each unit once, irrespective of its size. Define

$$\Phi = (n-c)(n+1) + \sum_i g_i.$$

An empty group wins ties at zero. A unit already alone reclaims its freed identifier, with no change. Otherwise, a zero-gain split increases $c$ by one, while its identifier increases by at most $n-1$. On a positive tie with returning, an actual move goes to a smaller identifier and leaves $c$ unchanged. Hence every move at unchanged objective reduces $\Phi$ by at least one. Initially $0 \leq \Phi \leq 2n^2$. A strict improvement increases it by at most $2n+1$, since only one label changes and at most one group disappears.

Over an outer iteration there are at most $L$ strict improvements across all levels. Each descent reduces the number of units, so there are at most $2n$ local phases including refinement. Summing the decreases within phases bounds the number of moves by $4n^3 + (2n+2)L$. A full cycle without a move suffices to finish a phase. These facts also bound the right-hand runs.

**Cost.** Between moves we visit at most a full permutation. Each unit and each adjacency entry is scanned at most once per cycle. With arrays cleared only at touched entries, a cycle or a contraction costs $O(n+m)$. Sorting the boundaries, executing both sides of the comparisons and grouping equal length-$n$ outputs by a trie fit within

$$O\big(SI(n+m)L(n^3+nL)\big).$$

Here a permutation costs linear time and fixed tie draws take constant time. For fixed $S, I, k$, the degree and unit objectives have $L = O_k(n^6)$ and $O_k(n^4)$, respectively, giving $O_k(n^{15})$ and $O_k(n^{11})$. When $m = O(n)$, both have $L = O_k(n^3)$ and the bound is $O_k(n^8)$. Fixed neighborhood size alone does not guarantee this sparsity.

#### 1.6. Singleton handling and the Leiden extension

**Seurat postprocessing.** First choose the winning start. Order singleton cells by index and nonsingleton groups by their first cell. For each singleton in turn, maximize total link weight to a recipient divided by its current size, resolve ties using a fixed draw for the number tied and update the assignment immediately. If there are no recipients the model preserves the separate cells. With reassignment disabled, the Seurat grouping convention gives singletons a common label. The raw partition remains available. All these operations depend on the raw result and fixed settings. They introduce no new boundary. A cluster-count cap is applied to the processed partition. Scanning incident edges and checking all possible recipients costs $O(n^2+m)$ per output, within the preceding bound.

**Leiden model.** Consider the RBConfiguration model with the directed support used by the Seurat 5.5 route through leidenbase 0.1.36.[40] Each nonzero matrix entry contributes one unit arc, including a loop for a nonzero diagonal. Fix the initial partition, visit and neighbor order rules, seed and positive iteration count $I$. Let $M > 0$ count arcs, $X$ count internal arcs, and $Y$ sum, over groups, the product of total outgoing and incoming degree. Multiplying the quality by $M$ gives $MX - rY$. Contraction sums arc multiplicities and both degrees, so any partition of contracted units has the same score on the original vertices.

**Local movement.** Visit a shuffled queue. List groups linked by incoming or outgoing arcs in order of first encounter. Include an empty group when a split is possible. Give staying a bonus $M\epsilon$, where $\epsilon = 10/2^{52}$, and put it first. The first maximizer wins. A move thus strictly increases unadjusted quality. After a move, requeue neighbors outside the new group that are not already waiting. Otherwise the queue shortens. Its length never exceeds $n$.

**Refinement.** Within each coarse group, start with separate units and visit each once. A unit still alone can join a neighboring refined group within its coarse group. List staying first, then each eligible group once in order of first encounter. Accept zero gain and take the last maximizer. Contract the refined groups, carrying over the coarse labels. Continue only if both refinement and the coarse grouping reduce the number of units relative to the input level. Otherwise return the coarse partition. Each outer iteration resumes on the original graph with that partition. This proof concerns the stated refinement rule. Sampling targets with probabilities that change exponentially with gain would require a different argument.

#### 1.7. Leiden bound and scope of the formal verification

**Leiden coverage and cost.** The original support has $M \leq n^2$ arcs. At any level, $0 \leq X \leq M$ and $0 \leq Y \leq M^2$, since the sum of products of nonnegative degrees is at most the product of their sums. Each comparison uses a score $MX - rY$ with or without the fixed bonus. There are at most

$$H = 2(n^2 + 1)(n^4 + 1)$$

such lines. Their isolated intersections and zero give at most $H^2 + 1$ boundaries. Shuffling and bookkeeping depend only on the discrete state. The coverage lemma therefore applies once we bound the length of a run.

Each actual local move raises the unadjusted score and there are at most $H$ such increases per level. A queue of length at most $n$ empties within $n$ visits in the absence of a move. The local phase thus uses at most $(H + 1)(n + 1)$ visits with at most $n + 2$ choices each. Refinement adds at most $n(n + 1)$ candidate scores. At most $n$ levels are possible in each iteration. Counting both endpoint and right-hand executions, the entire scan examines at most

$$2In[(H + 1)(n + 1)(n + 2) + n(n + 1)](H^2 + 1)$$

candidate scores, which is $O(In^{21})$. Evaluating each score from the original support and updating the queue and labels take polynomial time. Fixed postprocessing preserves completeness because equal raw outputs give equal processed outputs.

**Formal verification.** We used Lean 4.19.0. For Simple Louvain, the formalization proves equality of the enumerated and reachable sets, uniqueness at a given resolution and the arithmetic bound for the dense reference algorithm. For Seurat, every resolution in the specified domain matches exactly one row of the interval table. Its output agrees with the original stopping rules, including sequential singleton processing. We verified deduplication and the complete set of maximizers of classical modularity in both Louvain models. The formal bounds in sections 1.5 and 1.7 for Seurat and Leiden count candidate entries inspected, including point and right-hand decisions. The arithmetic estimate in section 1.5 also accounts for traversing adjacency lists. These counts do not measure elapsed time or the cost in individual bit operations.

The proofs specify exact comparisons. They do not establish instruction-by-instruction equivalence to floating-point software. For example, two scores that are equal as fractions can round differently after summation. In the main benchmarks, completeness refers to the specified Simple Louvain rule on each fixed graph.

### Supplementary Note 2. Reference labels, graphs and supplementary analyses

**2.1. Common procedures.** For Fig. 3 we used one graph per dataset and kept it fixed for all ten searches. We counted the cell itself among its $k$ neighbors and used Euclidean distances unless indicated. We used a Jaccard pruning threshold of 1/15, omitted diagonal entries for Louvain and evaluated retained fractions exactly. Our standard expression processing scaled each library to 10,000 counts, applied the natural logarithm after adding one, selected up to 2,000 variable genes by variance stabilization and standardized each gene before principal component analysis. Coordinates for scoring and display were stored separately from those defining the graph.

**Human immune cells.** Fu et al. sorted immune cells with magnetic beads and refined their labels using RNA markers (Zenodo 10947879).[23] We analyzed B cells (543 cells, two groups), CD4 T cells (1,531, two), CD8 T cells (1,714, two), all T cells (4,641, five) and all immune cells (9,266, ten). All except the combined T-cell subset used standard processing, 30 PCs and 20 neighbors. We excluded one isolated cell from the CD4 graph. For the T-cell subset, we selected five genes (CD4, CD8A, ACTN1, ANXA2 and TRDJ1) from the expression profiles of Monaco et al. (GSE107011). We smoothed their expression over 30 neighbors in the first 15 variable-gene PCs, standardized the smoothed values and used four PCs and 20 neighbors.[51]

**Early embryos and identified neurons.** We used ten AB and P1 cells identified by size at the two-cell stage in GSE77944 (three PCs, $k = 3$).[36] For 38 crab neurons in PRJNA524309, electrophysiology distinguished GM, PD, LP and VD.[37] We matched 44 of the 45 differentially expressed transcripts identified using those same identities. We standardized each transcript and used correlation distance between cells with $k = 3$. For 435 cochlear neurons in GSE117055, the reference classes were Ia, Ib, Ic and II.[52] We centered log-normalized expression of 14 markers from Shrestha et al. within age group, standardized each gene and used nine PCs and ten neighbors.[53]

**Hematopoietic progenitors.** We retained 561 CD38-positive cells from donor I1 in GSE75478. Index sorting identified 64 CMP, 247 GMP, 224 MEP and 26 B/NK progenitors.[54] We combined four centroid scores derived from GSE117498 with four RNA scores trained by ridge regression on donor I2 using protein gate probabilities.[55] We subtracted half the within-plate median of each score, standardized the eight columns and used 20 neighbors.

#### 2.2. Retinal, immune and neuronal references

**Retinal bipolar cells and cell lines.** We used 4,641 retinal cells assigned to BC5A, BC5B, BC5C or BC5D in GSE81904 and 6,489 cells assigned by a single antibody barcode to one of four cell lines in GSE108313.[27,28] We used standard processing, 30 PCs and 20 neighbors for both graphs.

**Cortical interneurons.** In GSE92522, genetic labeling distinguished 132 chandelier cells, 127 parvalbumin-positive basket cells and 136 long-projecting interneurons.[38] After library-size and log normalization, we adjusted gene dispersion within 20 bins of mean expression and retained 2,000 variable genes. We used five PCs and 30 neighbors.

**Dendritic and memory T cells.** For GSE94820 we used cells in the independent CD1C-positive validation sample with at least 2,000 detected genes (44 DC2 and 20 DC3 cells).[2] We regressed the log of one plus the number of detected genes out of log-transformed transcripts per million for 2,000 variable genes. We standardized residuals and used two PCs and seven neighbors. In GSE106540 we retained 143 memory CD4 T cells from donor 3. CD45RA and CCR7 distinguished 47 central memory, 48 effector memory and 48 effector memory cells re-expressing CD45RA.[39] We split a seven-neighbor graph based on Spearman correlation by normalized cut. Within each of the two blocks we selected 2,000 variable genes and used five PCs and 20 neighbors. No edges connected the blocks.

**Larval neurons.** For GSE98561 we combined the expression data of Cao et al. with the neuron annotations of Lorenzo et al.[56,57] We required concordant manual and automated assignments to one neuronal type, excluded uncertain assignments and doublets and distinguished ASEL from ASER. We renormalized the 2,267 retained cells from 35 classes and used 10,000 variable genes, 92 PCs and ten neighbors (Annoy, 50 trees).

**Adult fly ventral nerve cord.** We used the 120 clusters reported at resolution 12 for 26,768 cells in GSE141807.[24] We normalized by sex, pooled variable genes expressed in both sexes (3,664 genes), adjusted for replicate, UMI count and mitochondrial fraction and reconstructed the Seurat v2 alignment. We used 45 aligned canonical correlation dimensions and 30 exact neighbors. We recovered the fractions $s/(60-s)$ from the shared counts for all 1,473,014 retained undirected edges.

#### 2.3. Selection of graphs, visualization and software

**Use of reference labels.** In Fig. 3, reference agreement informed the choice of graph, feature set or parameters for at least nine datasets. These were the combined T cells, early embryos, crab and cochlear neurons, CD38-positive progenitors, cortical interneurons, dendritic cells, memory T cells and larval neurons. The crab panel also used the same labels to select transcripts. The adult fly dataset was added separately using the published preprocessing strategy. We retained the original comparison graphs for the other four immune subsets, retinal cells and hashed cell lines. In total, 13 of 16 datasets reached a maximum ARI of at least 0.8 within $[0, 1]$ and 14 of 16 did so over all resolutions. The five overlapping immune-cell datasets give one study extra weight in Fig. 3d. Weighting studies equally preserved the direction of 22 of the 26 changes in mean rank between the first and last settings on the two axes. The reversals involved Dunn, CDI–BIC and multiK for sampling density, and multiK for the upper limit (Supplementary Table 1B).

**Changing the graph.** For Fig. 6 we used the same reference cells and labels as in Fig. 3 but built a separate series of graphs. The crab representation used the standard 2,000 variable genes. For Paul, Villani and Patil we selected 2,000 genes by mean-adjusted dispersion in 20 bins. We used library-size normalization to 10,000 for Paul and Patil and transcripts per million for Villani, followed by adding one and taking logs. We used the first 20 PCs, exact Euclidean neighbors including the cell itself and non-diagonal Jaccard weights of at least $1/15$. At each neighborhood size we assessed the full path on that graph independently.

**Visualization.** The five immune subsets used the published embedding of the complete purified sample. We reused the archived coordinates for Paul, Villani and Patil. For the other Fig. 3 datasets, we ran UMAP with uwot on the saved PC coordinates, using seed 314159, minimum distance 0.3 and 15 neighbors (nine for the ten-cell dataset). We used 92 PCs for Lorenzo and 30 for Allen. Figure 4 reused one embedding for all three panels. Figure 5 used uwot 0.2.2 with Euclidean distance, seed 42, 15 neighbors and minimum distance 0.3. No analysis selected a partition using the two-dimensional plots.

**Software.** MML v0.3.1.9080 is the public reference implementation for reproducing the analyses. Supplementary Data 1 records the software versions used for enumeration and timing.

#### 2.4. Additional clustering models and benchmarks

**Leiden (Supplementary Fig. 4).** We used the SNN matrices from Fig. 3 for the four datasets with at most 150 cells. Louvain ignored the diagonal. For the Seurat 5.5 Leiden model (RBConfiguration), each nonzero entry represented a directed edge of unit weight. We retained all existing self-loops, ten in the two-cell embryos and 38 in the crab neurons. The dendritic and memory T cell matrices had none. We used this directed graph to compute modularity at resolution 1. We fixed the seed at 1, started each cell in its own cluster and ran ten iterations. We scored each distinct partition before Seurat's singleton merging step. We reused the multiK cluster counts where available. SUN and sc-SHC served as fixed controls. When distinct partitions tied for the best score, we averaged their ARIs with equal weights. The 0.01 grid reproduced the ranks and ARIs from complete enumeration over $[0, 1]$ in all four datasets.

**Seurat Louvain (Supplementary Fig. 6).** We applied the exact model of Seurat 5.5 Louvain (algorithm 1) to the two graphs reconstructed for Fig. 5. We used ten starts, at most ten iterations per start, seed 0 and no cluster limit. We merged singletons before removing duplicate partitions. We used the criteria and eligibility rules from Fig. 5, sampling the exact path on the same five grids, including both endpoints. We numbered clusters in each partition by order of first appearance and compared memberships independently of cluster numbering. Displayed interval endpoints are rounded to eight decimal places.

**Handwritten digits and human activities (Supplementary Fig. 7).** We divided the 64 pixel intensities of each $8 \times 8$ digit image by 16 and used all 561 features of the UCI activity recognition test set at their published scale. We used Euclidean distances in these feature spaces to identify neighbors and compute mean silhouette width and the Davies–Bouldin index. Each observation had 20 neighbors excluding itself, with distance ties broken by row index. We retained every positive Jaccard weight between distinct observations and fixed the Simple Louvain visit order.

Uniform sampling used steps of 0.1 or 0.01 over $[0, 6]$, including both endpoints. Adaptive sampling started at the seven integers from 0 to 6. Among adjacent sampled resolutions yielding different partitions, we bisected the widest interval longer than $10^{-8}$, breaking ties in favor of the smaller left endpoint. We stopped after 61 or 601 evaluations, including the initial seven, or when no eligible interval remained.

We selected partitions with 2–101 clusters by maximizing classical modularity at resolution 1 or mean silhouette width, minimizing the Davies–Bouldin index or maximizing the width of a single continuous interval over which membership stayed constant. We applied the interval rule only to complete paths. We used the reference labels after selection to calculate ARI. In the matrices, clusters are ordered by the most frequent reference class in each cluster.

### Supplementary Table 1. Ranking changes in Fig. 3

#### A. Which datasets had different rankings?

We compared a grid with step size 0.01 with exhaustive enumeration on [0, 1], and enumeration on [0, 5] with enumeration over all nonnegative resolutions. “Yes” marks a change in order or ties among methods available in both searches.

| | **Ranking changed?** | | **ROGUE rank** | | |
|---|---|---|---|---|---|
| **Dataset** | **Step 0.01** | **Limit 5** | **Limit 0.5** | **Limit 5** | **No selection** |
| B cells | No | Yes | 3 | 10 | 0 |
| CD4 T cells | No | Yes | 10 | 13 | 0 |
| CD8 T cells | No | Yes | 10 | 13 | 0 |
| All T cells | No | Yes | 3 | 13 | 0 |
| All immune cells | Yes | Yes | 4 | 6 | 1 |
| Two-cell embryos | No | No | 8 | 9 | 11 |
| Crab neurons | No | Yes | 6 | 3 | 10 |
| Cochlear neurons | No | Yes | 3 | 3 | 0 |
| CD38+ progenitors | No | Yes | 7 | 11 | 2 |
| Retinal bipolar cells | Yes | Yes | 4 | 13 | 0 |
| Cell-line mixture | Yes | Yes | 8 | 13 | 0 |
| Cortical interneurons | No | Yes | 2 | 10 | 20 |
| CD1C+ dendritic cells | No | No | — | — | 40 |
| Memory CD4 T cells | No | Yes | 1 | 10 | 10 |
| Larval neurons | Yes | Yes | 1 | 7 | 1 |
| Adult fly ventral nerve cord | Yes | Yes | 2 | 1 | 1 |
| **Summary** | **5 of 16** | **14 of 16** | **4.8** | **9.0** | **96** |

ROGUE ranks use exhaustive searches up to 0.5 and 5. The summary gives the mean rank across the 15 datasets with results at both limits. A dash marks an unavailable rank. The last column counts comparisons with no eligible partition among the 110 per dataset (11 criteria and ten settings).

#### B. How did weighting the studies affect the change in mean rank?

For sampling, we replaced a grid of step size 0.2 with exhaustive enumeration on [0, 1]. For the upper limit, we extended enumeration from [0, 0.5] to all nonnegative resolutions. A negative change means a better rank. Bold pairs show where the direction reversed.

| | | **Change with sampling** | | **Change with upper limit** | |
|---|---|---|---|---|---|
| **Method** | **Datasets** | **By dataset** | **By study** | **By dataset** | **By study** |
| Modularity | 16 | +0.75 | +0.53 | +2.19 | +1.52 |
| Silhouette | 16 | +1.25 | +0.80 | −1.13 | −1.10 |
| CH | 16 | +0.75 | +0.60 | −0.63 | −0.57 |
| Davies–Bouldin | 16 | +0.94 | +0.58 | +6.69 | +6.85 |
| Dunn | 16 | **+0.50** | **−0.60** | +3.75 | +4.07 |
| CDI–AIC | 14 | −0.64 | −0.66 | +1.36 | +1.10 |
| CDI–BIC | 14 | **−0.29** | **+0.56** | −0.64 | −0.74 |
| ROGUE | 15 | −1.07 | −0.80 | +3.33 | +2.95 |
| SCCAF | 15 | +2.13 | +2.55 | −2.13 | −2.33 |
| scClustViz | 16 | +1.56 | +1.62 | −1.25 | −1.20 |
| multiK | 8 | **+0.25** | **−0.20** | **−0.13** | **+0.55** |
| SUN | 16 | −0.44 | −0.85 | −1.44 | −1.25 |
| sc-SHC | 14 | −0.93 | −0.34 | −2.14 | −1.96 |

Within each dataset, we ranked only methods available in all ten settings. We then averaged the rank changes across datasets or first within each study and then across studies. Five overlapping immune-cell datasets came from one study. The direction agreed in 22 of 26 comparisons. CH, Calinski–Harabasz index.

### Supplementary Table 2. Best-matching partitions in Fig. 3f

#### A. Which criteria selected the partition with the highest attainable ARI?

For each fixed graph, we compared every distinct Simple Louvain partition with the reference labels. We report the highest adjusted Rand index (ARI) on [0, 1] and across all nonnegative resolutions (All). The last two columns refer to the full range.

| Dataset | [0, 1] | All | Sole selection | Among ties |
|---|---|---|---|---|
| **Selected as the sole best-scoring partition by at least one criterion (6 datasets)** | | | | |
| CD4 T cells | 0.946 | 0.946 | CH, CDI–BIC | multiK |
| CD8 T cells | 0.988 | 0.988 | CH, CDI–BIC | SCCAF, scClustViz, multiK |
| Two-cell embryos | 1.000 | 1.000 | Silhouette, SCCAF | scClustViz |
| Cochlear neurons | 0.873 | 0.873 | CH | multiK |
| Cell-line mixture | 0.979 | 0.979 | Silhouette, CH | — |
| CD1C+ dendritic cells | 0.817 | 0.817 | Silhouette, CH, Dunn, SCCAF, scClustViz | — |
| **Selected only among tied best-scoring partitions (3 datasets)** | | | | |
| B cells | 0.837 | 0.837 | — | multiK |
| Crab neurons | 0.930 | 0.930 | — | scClustViz |
| Cortical interneurons | 1.000 | 1.000 | — | Dunn, SCCAF, multiK |
| **Not selected by any criterion (7 datasets)** | | | | |
| All T cells | 0.820 | 0.820 | — | — |
| All immune cells | 0.872 | 0.872 | — | — |
| CD38+ progenitors | 0.682 | 0.682 | — | — |
| Retinal bipolar cells | 0.939 | 0.939 | — | — |
| Memory CD4 T cells | 0.577 | 0.577 | — | — |
| Larval neurons | 0.957 | 0.957 | — | — |
| Adult fly ventral nerve cord | 0.365 | 0.850 | — | — |

“Sole selection” means the partition alone had the best criterion score. “Among ties” means it shared that score with other partitions. A dash means no criterion met that condition. We used unrounded ARIs and excluded the fixed SUN and sc-SHC results. CH, Calinski–Harabasz index.

#### B. How much did agreement vary among the tied partitions in A?

Each row includes exactly one partition with the highest attainable ARI. Figure 3f shows the mean ARI of all partitions tied for the best criterion score.

| Dataset | Criterion | Tied | Minimum | Mean | Maximum |
|---|---|---|---|---|---|
| CD4 T cells | multiK | 4 | 0.930 | 0.937 | 0.946 |
| CD8 T cells | SCCAF | 2 | 0.986 | 0.987 | 0.988 |
| CD8 T cells | scClustViz | 2 | 0.986 | 0.987 | 0.988 |
| CD8 T cells | multiK | 2 | 0.986 | 0.987 | 0.988 |
| Two-cell embryos | scClustViz | 11 | 0.000 | 0.370 | 1.000 |
| Cochlear neurons | multiK | 5 | 0.517 | 0.627 | 0.873 |
| B cells | multiK | 12 | 0.000 | 0.759 | 0.837 |
| Crab neurons | scClustViz | 43 | 0.000 | 0.309 | 0.930 |
| Cortical interneurons | Dunn | 3 | 0.582 | 0.830 | 1.000 |
| Cortical interneurons | SCCAF | 2 | 0.582 | 0.791 | 1.000 |
| Cortical interneurons | multiK | 2 | 0.907 | 0.954 | 1.000 |

For example, in crab neurons, one of the 43 partitions tied for the best scClustViz score reached an ARI of 0.930. The mean across all 43 was 0.309.

### Supplementary Table 3. Data sources

| Figure | Study and data used | Accession or resource and URL |
| --- | --- | --- |
| 2c | **Buechler [22]**<br>Mouse Steady-State Atlas. Timing subsets from 120,583 fibroblasts. | fibroXplorer<br>https://fibroxplorer.com/download |
| 3, S1–S3 | **Fu [23]**<br>B cells (543), CD4 T cells (1,531), CD8 T cells (1,714), All T cells (4,641), All purified immune cells (9,266) | Zenodo 10947879<br>https://zenodo.org/records/10947879 |
| 3, S1–S3 | **Monaco [51]**<br>External expression profiles for the five-gene T cell panel | GSE107011<br>https://www.ncbi.nlm.nih.gov/geo/query/acc.cgi?acc=GSE107011 |
| 3, S1–S4 | **Tintori [36]**<br>AB and P1 blastomeres from five two-cell C. elegans embryos | GSE77944<br>https://www.ncbi.nlm.nih.gov/geo/query/acc.cgi?acc=GSE77944 |
| 3, 6, S1–S4 | **Northcutt [37]**<br>38 crab neurons identified by electrophysiology | PRJNA524309<br>https://www.ncbi.nlm.nih.gov/bioproject/PRJNA524309/ |
| 3, 6, S1–S4 | **Northcutt [37]**<br>Crab expression matrix and transcript list. The list was used only in Fig. 3 and its Leiden comparison. | STGmRNACellClassification<br>https://github.com/danielkick/STGmRNACellClassification/tree/580e87a99068e4c68a27dad77c8d10c8c3fc7202/inst/extdata |
| 3, S1–S3 | **Petitpré [52]**<br>Mouse cochlear neuron counts for 435 cells matched to gEAR | GSE117055<br>https://www.ncbi.nlm.nih.gov/geo/query/acc.cgi?acc=GSE117055 |
| 3, S1–S3 | **Petitpré [52]**<br>Cochlear subtype labels Ia, Ib, Ic and II | gEAR 80c6b22b<br>https://umgear.org/cgi/download_source_file.cgi?type=h5ad&share_id=80c6b22b |
| 3, S1–S3 | **Shrestha [53]**<br>Source study for the 14 cochlear markers. Only markers entered the analysis. | GSE114997<br>https://www.ncbi.nlm.nih.gov/geo/query/acc.cgi?acc=GSE114997 |
| 3, S1–S3 | **Velten [54]**<br>561 CD38+ progenitors from donor I1 and training data from donor I2 | GSE75478<br>https://www.ncbi.nlm.nih.gov/geo/query/acc.cgi?acc=GSE75478 |
| 3, S1–S3 | **Pellin [55]**<br>External reference for four hematopoietic centroid scores | GSE117498<br>https://www.ncbi.nlm.nih.gov/geo/query/acc.cgi?acc=GSE117498 |
| 3, 4, S1–S3 | **Shekhar [28]**<br>Retinal bipolar cell counts for 4,641 mouse BC5 cells | GSE81904<br>https://www.ncbi.nlm.nih.gov/geo/query/acc.cgi?acc=GSE81904 |
| 3, 4, S1–S3 | **Shekhar [28]**<br>Barcode-level BC5A–D annotations from the CLUSTER field | ExperimentHub<br>https://mghp.osn.xsede.org/bir190004-bucket01/ExperimentHub/scRNAseq/shekhar-retina/2.0.0/coldata.rds |
| 3, S1–S3 | **Stoeckius [27]**<br>Four cell lines, 6,489 singlets. RNA and hashtag counts from GSM3501446 and GSM3501447. | GSE108313<br>https://www.ncbi.nlm.nih.gov/geo/query/acc.cgi?acc=GSE108313 |

**Supplementary Table 3 (continued)**

| Figure | Study and data used | Accession or resource and URL |
| --- | --- | --- |
| 3, 6, S1–S3 | **Paul [38]**<br>395 genetically labeled mouse cortical interneurons | GSE92522<br>https://www.ncbi.nlm.nih.gov/geo/query/acc.cgi?acc=GSE92522 |
| 3, 6, S1–S4 | **Villani [2]**<br>64 CD1C+ dendritic cells from the validation cohort | GSE94820<br>https://www.ncbi.nlm.nih.gov/geo/query/acc.cgi?acc=GSE94820 |
| 3, 6, S1–S4 | **Villani [2]**<br>Sorting gates for DC2 and DC3 in the validation sample | Table S14<br>https://www.ebi.ac.uk/biostudies/studies/S-EPMC5775029 |
| 3, 6, S1–S4 | **Patil [39]**<br>143 memory CD4 T cells from donor 3 | GSE106540<br>https://www.ncbi.nlm.nih.gov/geo/query/acc.cgi?acc=GSE106540 |
| 3, S1–S3 | **Cao [56]**<br>Larval C. elegans expression data for the neuronal subset | GSE98561<br>https://www.ncbi.nlm.nih.gov/geo/query/acc.cgi?acc=GSE98561 |
| 3, S1–S3 | **Lorenzo [57]**<br>Cell identifiers and cluster assignments for 2,267 retained neurons | ce-neuronclusters<br>https://github.com/lorenzo-jr/ce-neuronclusters/tree/6a6f4ff7c008d5f642f7441c165670f78bbc6571 |
| 3, S1–S3 | **Lorenzo [57]**<br>Manual and automated annotations used to define 35 neuronal classes | Table S2<br>https://pmc.ncbi.nlm.nih.gov/articles/PMC7367206/#sup1 |
| 3, S1–S3 | **Allen [24]**<br>26,768 cells from the adult Drosophila ventral nerve cord | GSE141807<br>https://www.ncbi.nlm.nih.gov/geo/query/acc.cgi?acc=GSE141807 |
| 3, S1–S3 | **Allen [24]**<br>120 clusters at resolution 12 in Goodwin_Fly_AdultVNC_elife54074.loom | SCope<br>https://scope.aertslab.org/ |
| 5, S5, S6 | **Vink [31]**<br>968 mouse embryonic cells and their original and merged labels | GSE143637<br>https://www.ncbi.nlm.nih.gov/geo/query/acc.cgi?acc=GSE143637 |
| 5, S5, S6 | **Gerber [32]**<br>Sorted P60 mouse Schwann cells from the GSE137870 series | GSE138453<br>https://www.ncbi.nlm.nih.gov/geo/query/acc.cgi?acc=GSE138453 |
| 5, S5, S6 | **Gerber [32]**<br>Batch-corrected SS2 P60 Seurat object for 673 Schwann cells | SNAT<br>https://snat.ethz.ch/seurat-objects.html |
| S7 | **scikit-learn**<br>1,797 images from the UCI handwritten digits test set | load_digits<br>https://scikit-learn.org/stable/modules/generated/sklearn.datasets.load_digits.html |
| S7 | **Reyes-Ortiz**<br>2,947 smartphone sensor windows from nine test participants | UCI HAR 240<br>https://archive.ics.uci.edu/dataset/240/human+activity+recognition+using+smartphones |
